# Leveraging Lineage Addiction in Lung Adenocarcinoma with Oncogenic Transcription Factor-Responsive Gene Therapy

**DOI:** 10.64898/2026.12.09.771158

**Authors:** Elinor Y. Gottschalk, Cindy Wang, Stephen D. Gottschalk, Stuart Philp, Kelsie Dean, Dane Tow, Ian Padykula, Zara Meaby, Alessandra Metelli, Ngoc-Quynh Chu, John M. Wrangle

**Author notes:** Correspondence should be addressed to JMW. Work performed at: Medical University of South Carolina, Charleston, South Carolina, USA.

## Abstract

Cancer cells often depend on aberrantly expressed, lineage-specific transcription factors for survival. In non-small cell lung cancer (NSCLC) adenocarcinoma, the homeobox transcription factor (TF) NKX2-1 is overexpressed in 70–95% of tumors and is required for survival of NKX2-1-high cell lines. We leverage this dependency to restrict expression of a DNA-encoded immunotherapeutic payload to NKX2-1-high NSCLC using an AAV9-based gene therapy. We screened NKX2-1-responsive promoters in vitro and identified one that discriminated between NKX2-1-high and NKX2-1-low contexts while retaining transcriptional activity. Systemic AAV9 delivery of a luciferase reporter under this promoter showed tumor-restricted expression in NKX2-1-high xenografts, with detectable but proportionally lower off-target activity in the liver. AAV9 delivery of an anti-PD-L1/CD3 BiTE and IL-15 payload under this promoter was associated with measurable tumor delay in a humanized mouse model, changes in tumor-infiltrating lymphocyte populations, reduced PD-1 expression on CD4+ T cells and changes in hallmark pathways, without significant toxicity. Incorporating miR122 targeting sites in the 3’ UTR of the payload further reduced off-tumor liver expression. The NKX2-1-responsive promoter functioned in ex vivo human NSCLC tissue slices. These results map a possible approach to cancer therapy whereby oncogenic expression is exploited to target gene therapy to the cancer directly.

**Graphical Abstract:** 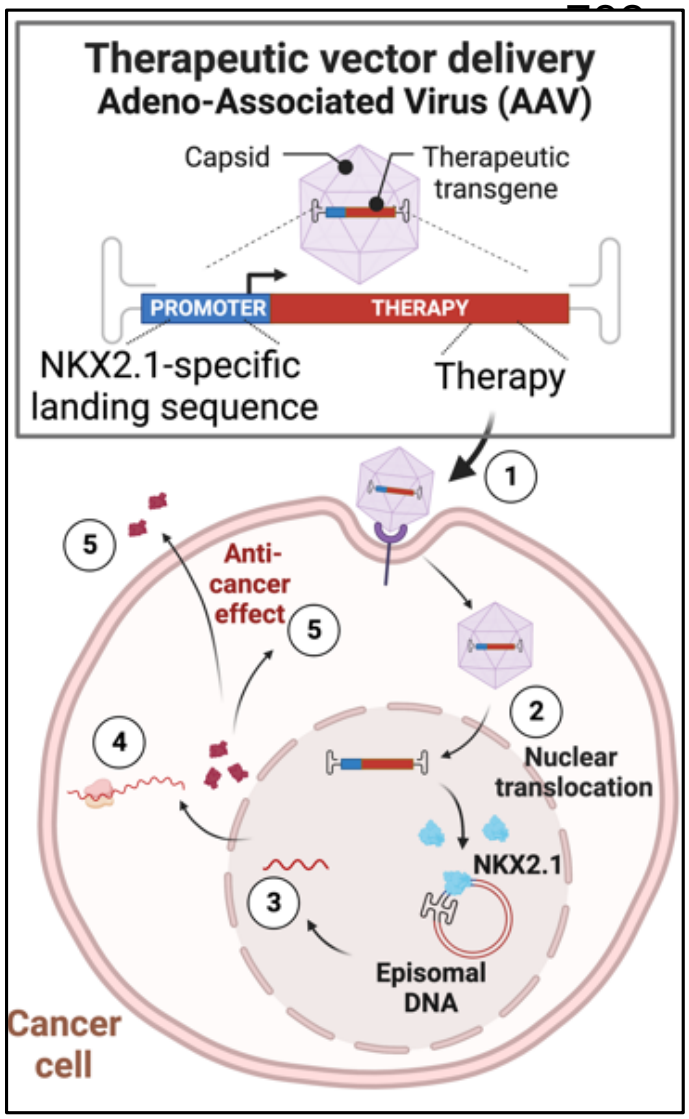

## INTRODUCTION

In carcinogenesis, gene repression orchestrated by Polycomb repressive complexes often becomes dysregulated^1^. The resulting widespread epigenomic changes can reactivate developmental transcriptional programs that are usually only active during embryogenesis or tissue specification. The aberrant expression of these lineage programs has been shown to contribute to oncogenic transformation and maintenance, and may result in lineage addiction when these transcription factors (TF) become essential for survival ^1–8^. Such dependency is documented across multiple tumor types, including lung cancer ^9–12^. In lung adenocarcinoma, the overexpression of the homeobox TF NKX2-1 (also known as TTF-1) is an example of lineage-specific dependency^10,13^. NKX2-1 is a master regulator of lung development and differentiation of alveolar type 2 (AT2) cells, specifying respiratory epithelial identity^14^. Clinically, NKX2-1 is overexpressed in 70–95% of non-small cell lung cancer (NSCLC) adenocarcinomas, where it is routinely used as a diagnostic marker^15–19^. Functional genomic analyses, including RNAi-based depletion and CRISPR screens, have shown that NKX2-1 expression is required for survival of NKX2-1-high-expressing lung cancer cell lines^10,20,21^.

Here, we explore a gene therapy approach for NSCLC. We use the high expression levels and transcriptional activity of NKX2-1 in lung cancer to drive production of a DNA-encoded, secreted, immunotherapeutic payload that is restricted to NKX2-1-high lung tumors. In the field of gene therapy, adeno-associated virus (AAV) is used as a vector for systemic delivery of DNA, with multiple FDA-approved therapies that target monogenic disorders. AAV9 in particular demonstrates broad systemic biodistribution in mice^22^ and has been safely administered intravenously in humans with the FDA-approved treatment for spinal muscular atrophy (Zolgensma, Novartis Gene Therapies, Bannockburn, IL)^23,24^. One challenge in designing DNA-based therapeutics for cancer is to avoid expression in normal tissues. In cancer therapeutics, AAV-based approaches have mostly focused on capsid engineering or intratumoral delivery to restrict transduction to tumor cells^25–27^. However, these strategies do not provide context-dependent transcriptional control, which is necessary in the case of systemic administration, where off-tumor transduction is unavoidable. Intratumoral delivery may not allow for contact with metastasized cancer cells. With normal NKX2-1 expression limited to lung (AT2 cells), thyroid, and hypothalamus, it is reasonable to design NKX2-1-responsive promoters to drive therapy expression as a strategy to achieve a level of transcriptional control^14^. Furthermore NKX2-1-high cancer cells that are dependent on NKX2-1 expression may not be able to downregulate the transcription factor in response to therapy^28,29^.

We systematically screened NKX2-1-responsive promoters in vitro, identified a promoter with differential activity in NKX2-1-high and NKX2-1-low contexts, and cloned this promoter upstream of either a reporter or an immunotherapeutic payload in an AAV9 vector for systemic delivery. As a proof-of-concept, we chose a dual therapeutic payload encoding human IL-15 and an anti-PD-L1/anti-CD3 bispecific T-cell engager (BiTE). The BiTE protein is comprised of two different antibody single chain variable fragments (scFv), and tethers T cells (via anti-CD3) to target tumors cells (via anti-PD-L1). PD-L1 is expressed in up to 75% of NSCLC tumors^30^. PD-L1/CD3 BiTE molecules have demonstrated potent redirected T-cell cytotoxicity and tumor control in preclinical models^31^, and clinical observations indicate that NKX2-1^+^/PD-L1^+^ NSCLC may be more responsive to anti-PD-1/PD-L1 blockade^32^. IL-15 is a cytokine that activates NK and CD8⁺ T cells and induces solid tumor regression in vivo^33^. Early-phase clinical evaluations of IL-15 superagonists show potential in patients with metastatic NSCLC^34^. While BiTEs have encouraging antitumor activity, the short serum half-life of 2-4 hours requires continuous infusion in the clinic^35,36^. In situ BiTE production by tumor cells offers a major advantage over recombinant protein administration. In this work, we assess both the specificity (in vitro and in vivo) and the in vivo therapeutic efficacy of an AAV9-delivered NKX2-1-responsive immunotherapeutic approach, introducing the conceptual and experimental basis for restricting cancer gene therapies to contexts defined by lineage-specific oncogenic transcription factors.

## RESULTS

### NKX2-1-responsive promoter shows specificity in NSCLC cell lines

Our first goal was to test a potential NKX2-1-responsive promoter in vitro. To test our hypothesis that the high levels of NKX2-1 in NSCLC could be used to drive expression of a payload downstream from an NKX2-1-responsive promoter, we began with the promoter region for the surfactant protein B (SFTPB) gene. NKX2-1 has been shown to interact directly with the promoter for SFTPB and to regulate SFTPB expression^37–42^. A simplified schematic of the 990 bases upstream from the SFTPB transcription start site is shown in **Figure 1A** (gray bar), including NKX2-1 binding sites (black), TATAA box (green), Myc/Max binding site (pink), and HNF-3 binding site (purple). The schematic was annotated using previously reported transcription factor binding sites available in the Match Suite tool in TRANSFAC (GeneXplain, GmBH) and from other publications^37–40^. The human NSCLC cell line, H441, expresses high levels of NKX2-1 (**Figure 1D**, first lane shows protein levels; mRNA is shown in **Figure 1E**). As a negative control, we attempted to knock-out NKX2-1 in H441 cells using CRISPR-Cas9, but the cells did not survive (data not shown). The A549 cell line does not have detectable protein or mRNA levels of NKX2-1 and tolerated CRISPR-Cas9 KO of the gene, allowing us to expand single cell KO clones of this line to use as a negative control for experiments. We placed the full SFTPB promoter upstream from the NanoLuc luciferase (Nluc) reporter and co-electroporated H441, WT A549, and *NKX2-1* KO A549 cells with the DNA construct and with a control plasmid containing the Firefly luciferase (Fluc) reporter under the constitutive PGK promoter. We allowed the cells to grow for 48 hours and then measured the Nluc and Fluc signals consecutively with the Dual-Luciferase Reporter Assay System, (Promega, Madison, WI, USA; Cat. # N1610). The full SFTPB promoter was active in H441 cells, had very low activity in the WT A549 cells, and even lower activity in the *NKX2-1* KO A549 cells (**Figure 1B**). The Nluc signal was normalized to the Fluc signal for each well. These initial results indicated that the SFTPB promoter was behaving in an NKX2-1-dependent manner in our system. We next optimized NKX2-1-specific activity in a panel of cell lines with varying NKX2-1 expression and dependence. The panel included 6 more NSCLC lines and one normal human lung cell line derived from immortalized non-tumorigenic normal human lung tissue (BEAS-2B). We identified NSCLC cancer cell lines for the panel based on *NKX2-1* gene expression and Gene Effect (via a CRISPR-Cas9 KO screen) data in the DepMap database^21,43^ (**Figure 1C**). We verified NKX2-1 protein and mRNA levels in the cell lines (**Figure 1D and E**, respectively). We attempted to knock-out NKX2-1 in two additional high-expressing cell lines (H2087 and H2935) but again were unable to successfully expand single cell clones (data not shown). Our observations validate the Gene Effect score for H441 and H2087 in the DepMap CRISPR screen and suggest that H2935 is also dependent on the transcription factor.

**Figure 1:**
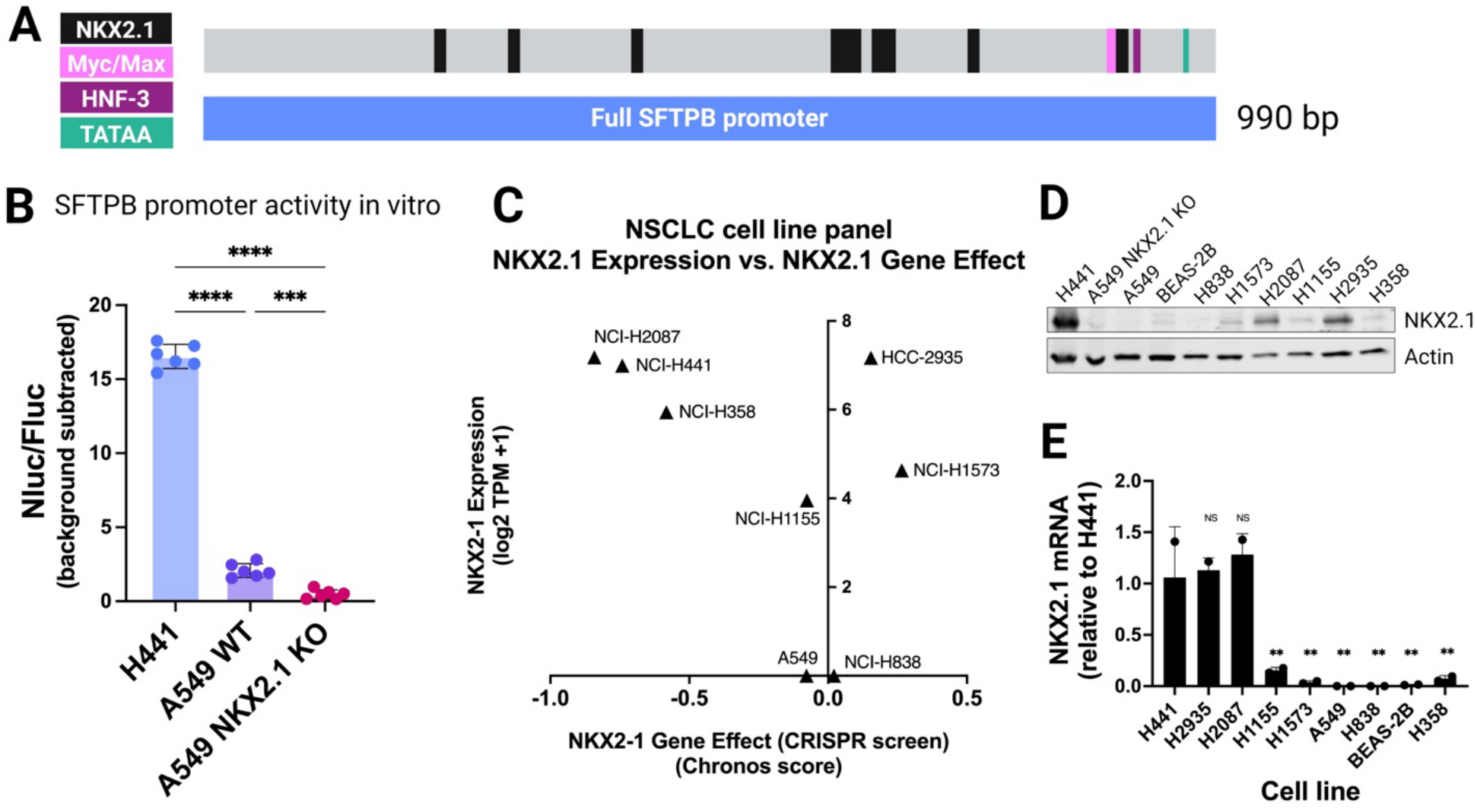
In vitro verification of the SFTPB promoter as NKX2-1-responsive. 1A: Schematic illustration of the SFTPB promoter. Gray bar shows NKX2-1 binding sites (black), TATAA box (green), Myc/Max binding site (pink), and HNF-3 binding site (purple). Annotated based on previously reported TFBSs using the Match Suite tool from GeneXplain, GmBH, and the literature^1–4^. 1B: Activity of the SFTPB promoter in NSCLC cell lines (H441, A549, and A549 *NKX2-1* KO, blue, purple, and magenta, respectively) at 48 hours post-electroporation with DNA plasmids. Nluc (under SFTPB promoter) was normalized to Fluc (undr PGK promoter) for each well. Background from the Nluc reporter under no promoter was subtracted for each cell line. All data represent the mean (SD) (n=6) (Ordinary one-way ANOVA with Tukey’s multiple comparisons test; ****p<0.0001, ***p=0.0005). 1C: NKX2-1 expression (y-axis) and *NKX2-1* Gene Effect (x-axis) in human NSCLC cancer cell lines selected for the panel. Data and graph generated in DepMap, Broad, depmap.org. 1D: NKX2-1 protein levels in the human NSCLC cell line panel. Protein lysates were run on a 10% SDS-PAGE gel, transferred and probed with anti-NKX2-1 (upper bands) and anti-Actin (lower bands) antibodies. 1E: *NKX2-1* mRNA levels in NSCLC cell lines. Data were normalized to GAPDH and presented as relative expression to H441. Data represent the mean (SD) (n=3) (one-way ANOVA with multiple comparisons corrected by Dunnett test; **p<0.005, ns not significant, each condition compared to H441).

Next, we modified the SFTPB promoter to try and tune the activity and specificity of the NKX2-1 responsive sequence. We generated short variants of the full SFTPB promoter (**Figure 2A**). We subcloned the promoter variants upstream from the Nanoluciferase reporter and screened them for NKX2-1 specificity with Dual-Luciferase Reporter Assays in the cell line panel (**Figure 2B**). The Nanoluc signal was normalized to Fluc signal, which was under the constitutive PGK promoter and co-electroporated into all conditions as a transfection efficiency control. Our results indicated that the SFTPB promoter can drive reporter expression in an NKX2-1-dependent manner, with higher activity shown in the NKX2-1-high cell lines compared to NKX2-1-low cell lines (**Figure 2B**, blue bars). However, the full promoter and even the 2b promoter including the TATAA box still showed significant activity in two NKX2-1 low-expressing cells lines (H1573 and A549) (blue and purple bars, respectively, **Figure 2B**). The activity in NKX2-1-low cells was abrogated by removing the TATAA box from the 2b promoter which also resulted in decreased activity in NKX2-1-high cell lines (orange bars, **Figure 2B**). When cut in half, the 3’ section of the 2b promoter (yellow) retained activity in 2 out of the three NKX2-1-high cell lines and showed no activity in the NKX2-1-low cell lines, whereas the 5’ section of the promoter (dark gray) lost activity in all cell lines. We attempted to increase the strength of the 2b promoter (orange) while retaining the apparent specificity for NKX2-1-high contexts by doubling the sequence in tandem (**Figure 2A**). When doubled, the promoter (2b2b) exhibited increased activity in the NKX2-1-high cell lines and remained inactive in the NKX2-1-low cell lines (magenta bars, **Figure 2B**). We further validated the 2b promoter for NKX2-1-specific activity by adding back human NKX2-1 in A549 *NKX2-1* KO cells (**Figure 2C**). We titrated the amount of plasmid DNA electroporated into the cells and observed activity only once the *NKX2-1* DNA was at the highest concentration (2ug/1x10^6^ cells). We repeated these experiments in another NKX2-1-low cell line, H838, and observed similar results (**Supplemental Figure 1**). Since our future goal was to test the constructs in vivo to detect off-tumor/on-target expression, we wanted to verify that both the human and mouse NKX2-1 could activate reporter expression from the experimental promoter. The mouse and human NKX2-1 proteins are 98.12% homologous, differing at 6 amino acid residues, none in the conserved homeodomain region responsible for DNA-interaction. We co-electroporated human or murine *NKX2-1* cDNA, the Nluc reporter under our experimental 2b promoter, and the Fluc reporter under the PGK promoter, into A549 *NKX2-1*-KO cells and conducted Dual

**Figure 2:**
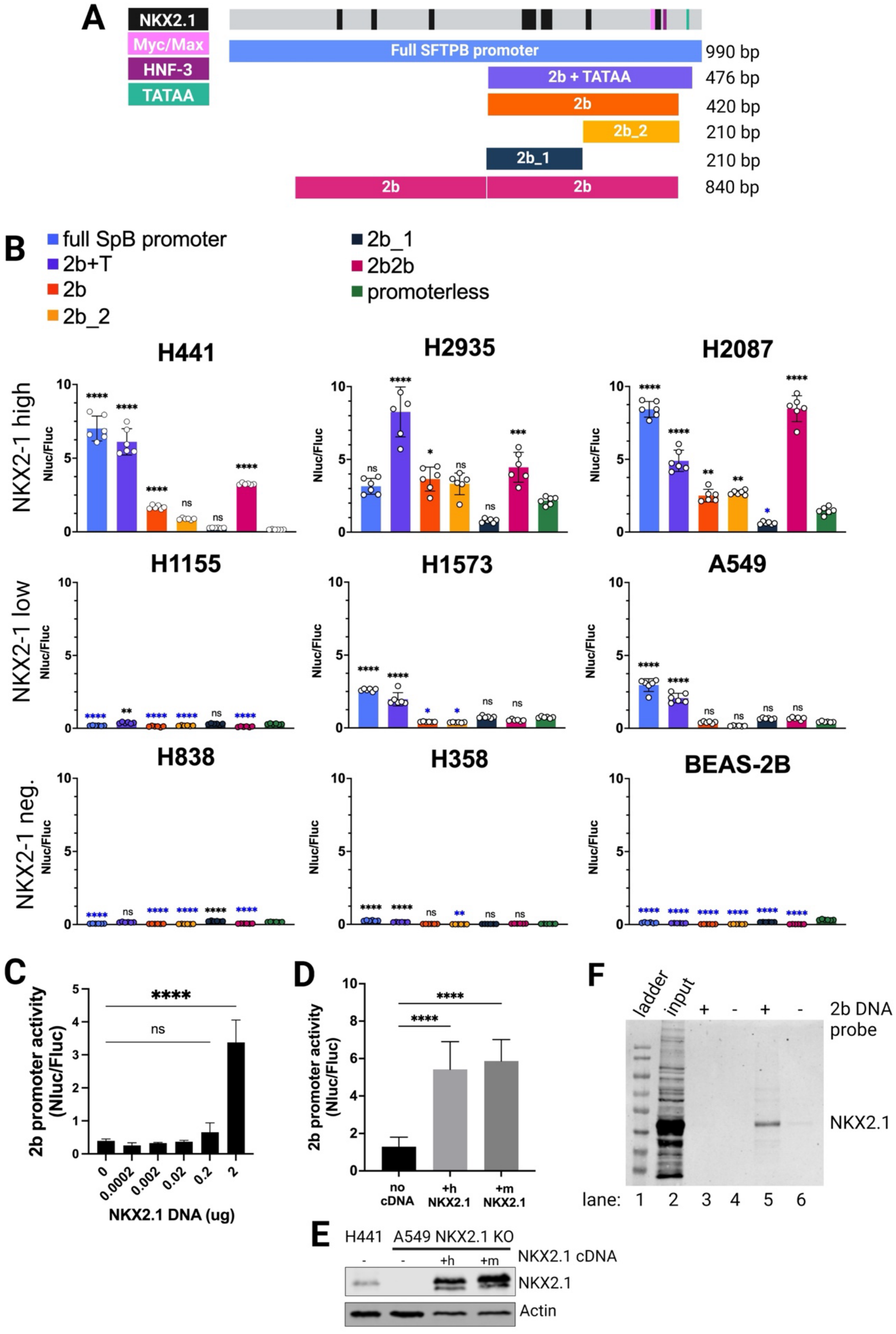
Design and verification of SFTPB promoter variants in human NSCLC cell line panel. 2A: Schematic illustration of the SFTPB promoter and variants of the promoters that were investigated. 2b+TATAA (purple bar) includes TATAA box and NKX2-1, Myc/Max, and HNF3 binding sites, 2b (orange) has the TATAA box removed, 2b_1 and 2b_2 (dark grey and yellow, respectively) are 2b cut in half, 2b2b (magenta) is the 2b promoter (orange) repeated twice. 2B: Dual luciferase reporter assays showing the activity of promoter variants in the NSCLC cell line panel (Nluc/Fluc). All data represent the mean (SD) (n=6) (one-way ANOVA with multiple comparisons corrected by Dunnett’s test; for increased activity marked in black: ****p<0.0001; for decreased activity marked in blue: *p<0.05; ns not significant). Experiments are representative of three. 2C: Dual luciferase reporter assay of 2b promoter activity (Nluc/Fluc) in A549 *NKX2-1* KO cells with the addition of *NKX2-1* cDNA. 2D: Dual luciferase reporter assay of 2b promoter activity (Nluc/Fluc) in A549 *NKX2-1*-KO cells +/- the addition of *NKX2-1* DNA (human and mouse); ****p<0.0001. All data represent the mean (SD) (n≥3) (one-way ANOVA with multiple comparisons corrected by Dunnett test; ****p<0.0001). 2E: Western blot for NKX2-1 showing endogenous levels in H441 cells, A549 *NKX2-1* KO cells, and exogenous expression of human and mouse *NKX2-1* and 48h post-electroporation with cDNA. Actin is shown as a loading control. 2F: Western blot probed with anti-*NKX2-1* antibody. Lane 1: molecular weight ladder, lane 2 (input): H441 protein lysate, lane 3 and 4: H441 lysate + streptavidin beads and + or - biotinylated 2b DNA probe (lane 3 and 4, respectively) where after the pull-down, the beads were washed with 0.5% NP40 wash buffer and PBS, lanes 5 and 6: H441 lysate + streptavidin beads + or -biotinylated 2b DNA probe (lane 5 and 6, respectively) where after the pull-down, the beads were washed only with PBS.

Luciferase Reporter Assays at 48 hours post-electroporation. We observed activation of the 2b promoter with the expression of both the human and mouse NKX2-1 constructs (**Figure 2D**) and in H838 cells (**Supplemental Figure 1**). We confirmed expression of the human and mouse NKX2-1 constructs by Western blot (**Figure 2E**). To confirm that NKX2-1 was able to bind the 2b promoter, we use biotinylated primers to amplify the 2b sequence from plasmid DNA. We incubated the biotinylated 2b DNA probe with H441 protein lysate and streptavidin agarose beads and ran the resulting bound proteins on an SDS-PAGE gel and probed the membrane for NKX2-1 (**Figure 2F**). When comparing bound proteins from H441 lysate incubated with the biotinylated 2b DNA probe versus H441 lysate incubated with the beads only (lanes 5 and 6, respectively, **Figure 2F**), NKX2-1 was enriched in the sample that included the 2b DNA probe. If the beads were washed after incubation with a detergent-containing wash buffer (NP40), NKX2-1 was no longer bound to the beads (lanes 3 and 4, **Figure 2F**). Overall, our in vitro results indicated that with the deletion of the 5’ half and the TATAA box of the SFTPB promoter we were able to achieve better specificity in an NKX2-1-high context. By doubling the responsive region, we were able to increase NKX2-1 responsiveness in NKX2-1-high contexts and retain specificity.

### NKX2-1-responsive promoter in vivo shows specific activity in NKX2-1-high tumors, but is also active in the liver

We proceeded with in vivo experiments using the 420 bp sequence as a promoter (2b promoter, orange bar, **Figure 2A),** placed upstream from Firefly Luciferase in in vivo grade AAV9 (Viral Vector Core, University of South Carolina. Our goal was to determine whether the experimental promoter would function in vivo in an NKX2-1-specific manner with systemic administration. Female NSG mice were inoculated subcutaneously with either the NKX2-1-negative cell line (A549 *NKX2-1*-KO) or the NKX2-1-high cell line (H441), both expressing the dTomato reporter (**Supplemental Figure 3**). Following intravenous (via tail vein injection) of the AAV9-luciferase under the experimental 2b promoter, luciferase signal was clearly localized to the area of the H441 tumors but absent in the A549 *NKX2-1*-KO tumors at day 7. In contrast, mice injected intravenously (via tail-vein) with AAV9 containing Firefly Luciferase under a strong constitutive promoter (CMV) showed diffuse, strong, luciferase expression at 7 days post-administration (**Supplemental 3B**). In another pilot experiment, we observed that the luciferase signal driven by the 2b promoter in subcutaneous H441 tumors increased from day 4 to day 7 post-AAV injection and did not increase further at day 14 (**Supplemental Figure 3C and Supplemental Figure 2**). Because of this, we decided to image mice at day 7 post-AAV administration for subsequent reporter biodistribution studies. The 2b promoter showed two things in these preliminary in vivo experiments. First, reporter payload localized directly to tumors, with no off-tumor signal even with intravenous administration of the AAV9. Second, payload expression was restricted to NKX2-1-high tumors.

Next, we wanted to test increasing the strength of the 2b experimental promoter in vivo in NKX2-1-high tumors by doubling the promoter sequence in tandem, as we had done in vitro (magenta bars in **Figure 2A and 2B**). The luciferase signal we observed in our initial in vivo experiments shown in **Supplemental Figures 2 and 3** was relatively low. Our hypothesis was that by doubling the 2b promoter region, we would increase payload production in the H441 tumor in vivo but still be able to retain tumor-localized production. In these constructs we also replaced the Firefly luciferase reporter with the Luc2 reporter (the codon optimized Firefly luciferase, which gives greater signal). In vivo grade AAV9 was manufactured by VectorBuilder Inc. **Figure 3A** shows the biodistribution of AAV9-Luc2 with Luc2 under control of experimental promoters (2b and 2b2b) at two doses (1E11 and 1E12 vg/mouse) in H441 tumor-bearing NSG mice at day 7 post-AAV9 systemic administration. Again, we observed the Luc2 signal mainly restricted to the subcutaneous H441 tumors with both promoters and at both doses. The single 2b promoter appeared to drive less Luc2 expression than the doubled promoter (2b2b), especially at the lower dose (1E11 vg/mouse) (**Figure 3A**). There was significant Luc2 signal versus background with both promoters (2b and 2b2b) at the high dose (1E12) (**Figure 3C**). However, quantification of the in vivo Luc2 signal for the low dose was not statistically significant compared to the background of untreated mice. We repeated experiments with the 2b2b promoter in mice bearing H2087 NKX2-1-high tumors and A549 *NKX2-1*-KO tumors and observed higher levels of Luc2 expression in the H2087 tumors of mice administered the higher dose of AAV9 versus the A549 *NKX2-1*-KO tumors (**Supplemental Figure 5**). The third NKX2-1-high cell line in our panel, H2935, did not successfully form subcutaneous tumors in our hands (not shown).

**Figure 3:**
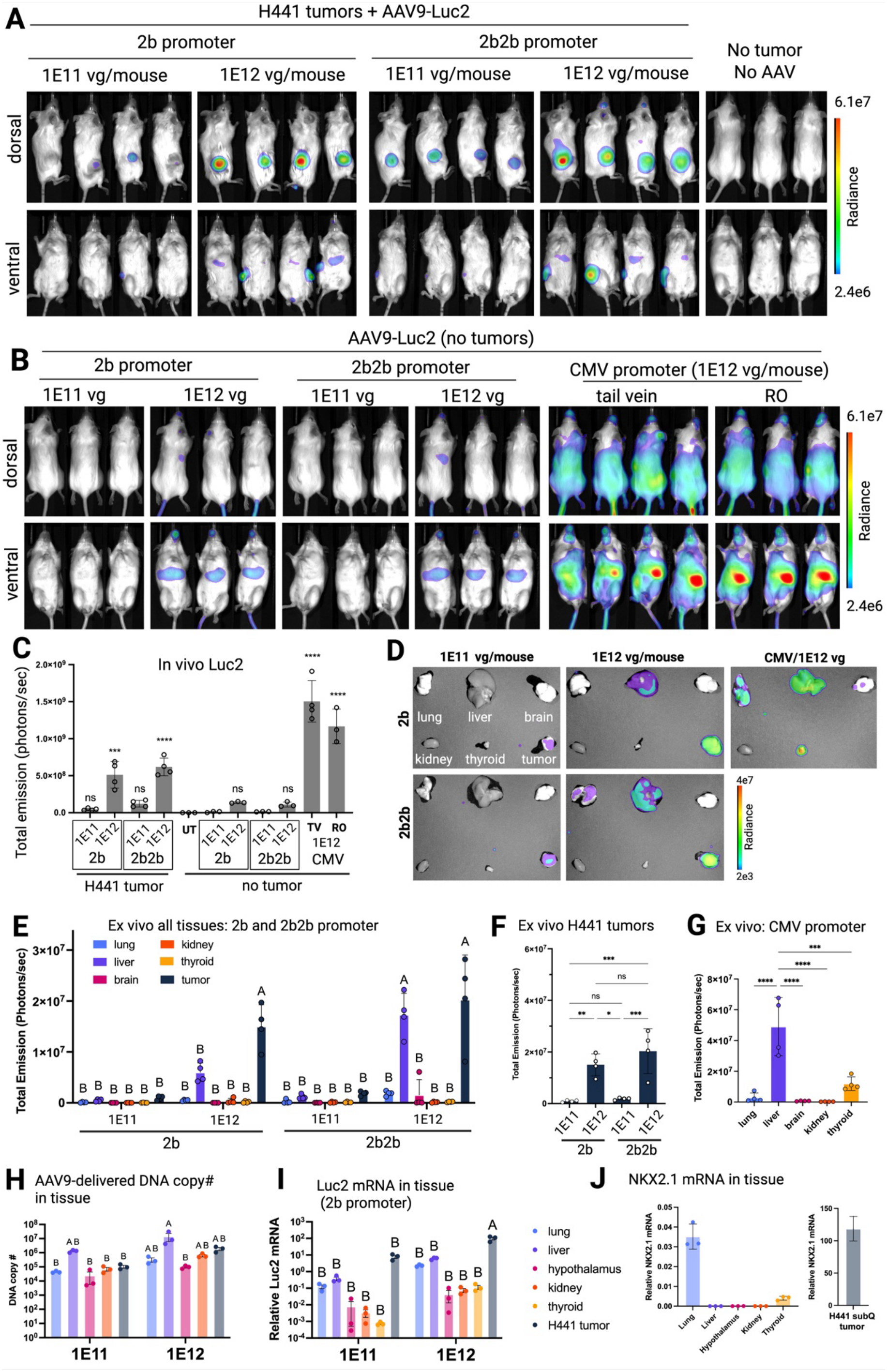
Specificity of the NKX2-1-specific promoters in vivo depends on the promoter variant and dose of AAV9 and molecular biodistribution of AAV9 genome and reporter payload under experimental promoters in mouse tissues. 4A: Biodistribution of AAV9-Luc2 with Luciferase under control of experimental promoters (2b and 2b2b) at two doses (1x10^11^ and 1x10^12^ vg/mouse) in H441 tumor-bearing NSG mice. Mice were imaged at day 7 post-AAV9 systemic administration (retro-orbital). Luciferase signal is mainly restricted to subcutaneous flank tumors. 4B: Biodistribution of AAV9-Luc2 with Luciferase under control of experimental promoters (2b and 2b2b) at two doses (1x10^11^ and 1x10^12^ vg/mouse) or constitutive promoter CMV (1x10^12^ vg/mouse) in non-tumor-bearing B6 Albino mice. Mice were imaged at day 7 post-AAV9 systemic administration. CMV-Luc2 AAV9 was administered via tail vein or retro-orbitally (RO). 4C: Quantification of in vivo luciferase signal from dorsal images shown in 3a and 3b (total emission in photons/sec). All data represent the mean (SD) (n=4 or n=3) (one-way ANOVA with multiple comparisons corrected by Dunnett’s test; each condition vs. UT control (no tumor, no AAV) ****p<0.0001; ***p=0.0003; ns not significant). 4D: Ex vivo imaging of tissues from mice in 3A and mice that received CMV-Luc2 AAV9 in 3B. Representative examples for each condition are shown. 4E: Total emission for ex vivo imaging of tissues from all mice in 3A as illustrated in 3D. All data represent the mean (SD) (n=4) (Ordinary two-way ANOVA; groups with a common letter are not statistically different, while those with no letters in common differ significantly (Tukey’s post-hoc test; α = 0.05)). 4F: Total emission for ex vivo imaging of tumors from mice administered systemically with 2b or 2b2b-Luc2 AAV9 shown in 3A. All data represent the mean (SD) (n=4) (one-way ANOVA with Tukey’s multiple comparisons test; 2b 10^11^ vs. 2b2b 10^12^, 2b2b 10^11^ vs. 2b2b 10^12^: ***p=0.0006 and 0.0008, respectively; 2b 10^11^ vs. 2b 10^12^: **p=0.0070; 2b 10^12^ vs. 2b2b 10^11^: *p=0.0112; 2b 10^11^ vs. 2b2b 10^11^ and 2b 10^12^ vs. 2b2b 10^12^ were not significant). 4G: Total emission for ex vivo imaging of tissues from mice administered systemically with CMV-Luc2 AAV9 shown in 4B. 4H: Copy number of Luc2 DNA (AAV9-delivered DNA) in tissues from RO-injected AAV9 (1E11 and 1E12) in mice (not including thyroid). Data represent the mean (SD) (n=3); (Ordinary two-way ANOVA; groups with a common letter are not statistically different, while those with no letters in common differ significantly (Tukey’s post-hoc test; α = 0.05)). 4I Relative Luc2 mRNA in tissues from mice RO-injected with AAV9-Luc2 (1E11 and 1E12). Data represent the mean (SD) (n=3); (Ordinary two-way ANOVA; groups with a common letter are not statistically different, while those with no letters in common differ significantly (Tukey’s post-hoc test; α = 0.05)). 4J: Relative *NKX2-1* mRNA in mouse tissues and H441 subQ tumor.

With the Luc2 reporter we observed some off-tumor signal in mice administered the higher dose of AAV9 whether 2b or 2b2b. Ex vivo imaging of organs confirmed expression in the liver and lung (**Figure 3D and 3E**). We repeated the biodistribution experiments in non-tumor-bearing B6 Albino mice and observed signal in the liver region with both experimental promoters (**Figure 3B**). The in vivo luciferase signal in the non-tumor-bearing mice was not significant compared to background when treated with the AAV9 containing the experimental promoters (untreated (UT), **Figure 3C**). Only mice bearing H441 tumors showed significant increase in luciferase signal with the experimental promoters when virus was administered at the high dose (1E12) (**Figure 3C**). We performed ex vivo imaging of organs and tumors to better understand the biodistribution of each experimental promoter activity on a per organ basis (**Figure 3D**). We analyzed lung, brain (hypothalamus), and thyroid because these tissues are known to express NKX2-1, while the kidney and liver do not express NKX2-1^44,45^. Presence or absence of NKX2-1 protein in these mouse tissues was confirmed by IHC (not shown). The kidney is not typically transduced by AAV9^46^, whereas the liver typically exhibits high AAV9 transduction levels^47^. Ex vivo imaging confirmed significantly higher levels of Luc2 signal in the excised tumor compared to most other organs analyzed (lung, brain, kidney, and thyroid), with both promoters (2b and 2b2b) and at both doses (**Figure 3E**). The Luc2 signal in the liver only reached the levels observed in the tumor with the doubled promoter (2b2b) and at the high dose of virus. To better understand the activity of the two promoters at the two doses of AAV9 just in the H441 tumors, we compared the ex vivo Luc2 signal and found that the two promoter activities (2b versus 2b2b) at the same dose were not significantly different (**Figure 3F**). We also tested that the two routes for intravenous delivery of AAV9 were comparable (tail vein or retro-orbital) using AAV9-Luc2 with the reporter under the control of the constitutive promoter CMV (1E12 vg/mouse) (**Figure 3B**, right panels). Mice were imaged at day 7 post-AAV9 systemic administration and organs were imaged ex vivo (**Figure 3D-G**).

Our experimental promoters resulted in very low or undetectable reporter expression in NKX2-1-expressing tissues (lung, brain and thyroid). We sought to quantify these observations with RT-qPCR and we were also interested in investigating the observed activity of our experimental promoters in the liver, despite no NKX2-1 expression in this tissue. We hypothesized that a potential high level of AAV9 transduction in the liver may be contributing to reporter expression in this tissue. We extracted DNA and RNA from tissues and conducted qPCR with primers to detect the Luc2 reporter DNA (as a measure of viral entry) and Luc2 mRNA for expression. In **Figure 3H**, we show the copy number/µg of DNA in each tissue and the H441 tumors. The promoter (2b versus 2b2b) did not affect the amount of viral entry, with comparable amounts of DNA measured in each tissue type for the same dose (not shown). The high dose (1E12 vg/mouse) samples contained 10-fold more AAV9-Luc2 DNA in each tissue than the low dose (1E11 vg/mouse). At both doses, AAV9 was more efficient at transducing the liver than the other tissues analyzed by more than 10-fold (thyroid was not analyzed due to insufficient tissue). To measure relative transcription of the Luc2 reporter from our experimental promoter (2b), we conducted RT-qPCR with extracted RNA from the tissues (**Figure 3I**). *NKX2-1* mRNA levels for each tissue are shown in **Figure 3J**. We calculated our experimental promoter activity in the different tissues based on the amount of viral entry and reporter expression and found our experimental promoter was more than 250-fold more active in the H441 tumor than in the liver at the low dose (1E11) and 125-fold more active at the high dose (1E12) (**Supplemental Table 4**). Even though 10-fold more virus gained entry to the liver than the tumor, the NKX2-1-responsive promoter was significantly more active in the tumor.

### miR122 targeting sites reduce off-target NKX2-1-responsive promoter activity in the liver

Our biodistribution studies showed activity from the experimental promoter in the liver at the higher dose (1E12 vg/mouse), albeit much lower than in the H441 tumor. The promoters we used (2b and 2b2b) both contain Hepatocyte Nuclear Factor 3 family (FOXA1, FOXA2, and FOXA3) transcription factor binding sites present in the endogenous SFTPB promoter region (**Figs 1A and 2A, purple**). HNF-3 is a transcription factor high in the liver and was shown to interact with the SFTPB promoter, which could explain the off-target activity^37^. We tried deleting the HNF-3 binding site and converting it to liver repressor sequences or to NKX2-1 binding sites but could not achieve expression with the original promoter in liver cell lines (AML12, Hepa1-6, or HepG2) to use as a control to test the success of the modifications (not shown). We tested a strategy to use miRNA targeting sites in the 3’UTR of our construct to post-transcriptionally repress the AAV-delivered payload, which has been used previously in AAV-based gene therapy studies^48^. We placed 3 tandem repeats of targeting sites for liver-specific miR122^49^ in the 3’ UTR of the Luc2 reporter gene and delivered 1E12 vg of AAV9 systemically to mice bearing H441 flank tumors (**Fig 4A-C**). In vivo and ex vivo imaging clearly demonstrated the significant reduction of reporter expression in the liver with the inclusion of miR122 targeting sites, without losing expression in the H441 tumor (**Fig 4C**).

**Figure 4:**
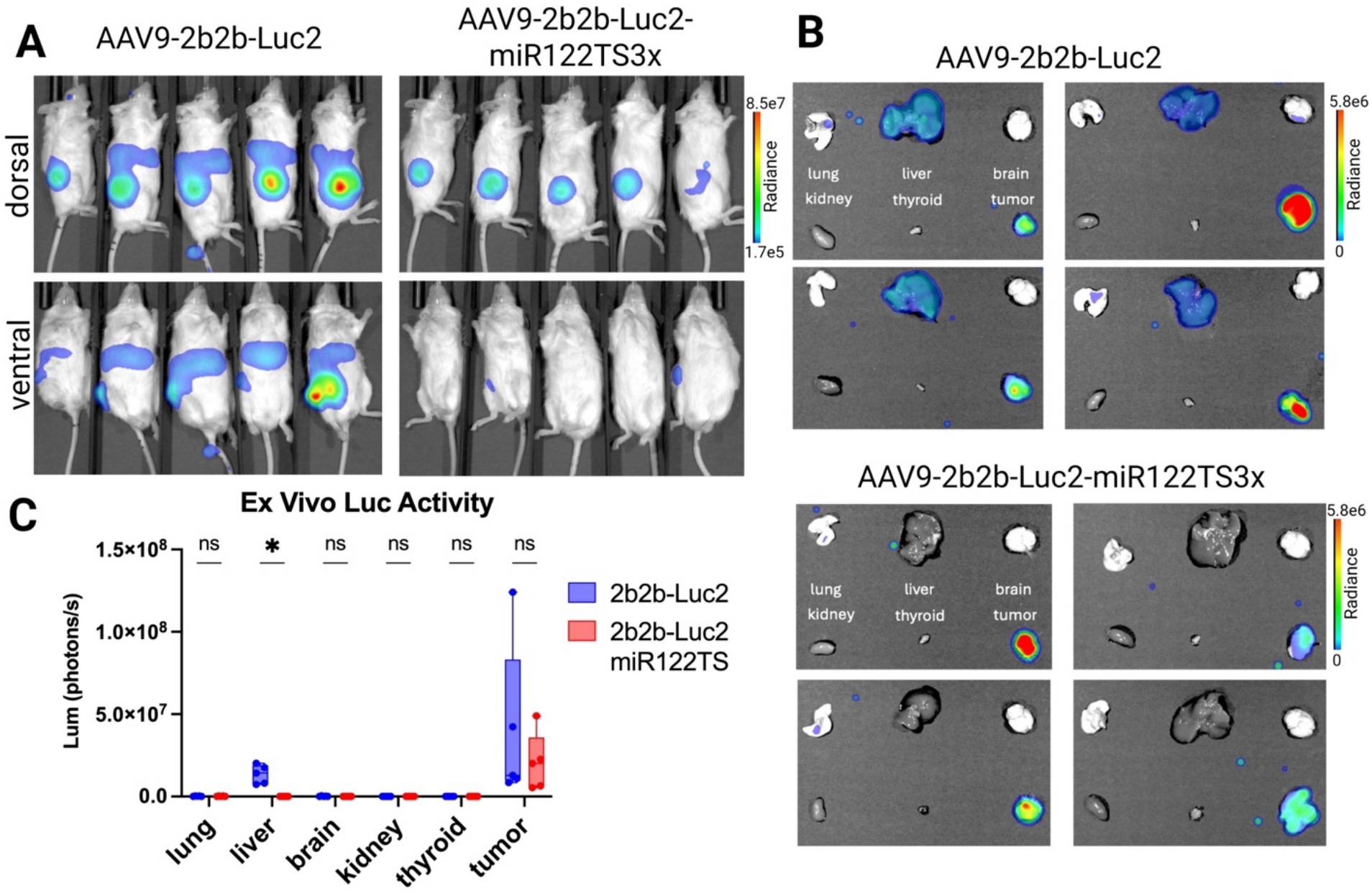
3’ UTR miR122 targeting sites reduce liver expression from 2b2b promoter. 4A-C: miR122 target sites in 3’UTR reduce expression in mouse liver from 2b2b promoter. NSG mice were inoculated subcutaneously with 5E6 H441 cancer cells and allowed to grow. When tumors reached 400 mm^3^, AAV9-Luc2 under 2b2b promoter +/- miR122 targeting sites was administered retro-orbitally at 1E12 vg/mouse. 4A: In vivo imaging at day 7 post-AAV9 injection. AAV9-2b2b-Luc2 on the left and AAV9-2b2b-Luc + miR122 targeting sites in the 3’UTR on right. 4B: Ex vivo imaging of tissues from mice in panel A. Tissues shown are lung, liver, brain, kidney, thyroid, and H441 tumor. AAV9-2b2b-Luc2 on the top and AAV9-2b2b-Luc + miR122 targeting sites in the 3’UTR on the bottom. 4C: Total emission for ex vivo imaging of tissues from all mice in A. All data represent the mean (SD) (n=5) (Multiple unpaired t tests (Holm-Šidák’s multiple comparison test; α = 0.05, *p<0.001; ns not significant).

Systemic administration of high dose of AAV9-delivered CD3xPD-L1 BiTE under the NKX2-1-responsive promoter slows tumor growth in humanized NSG mice, alters immune compartments, and transcriptomic analysis reveals differences in hallmark gene signatures.

Our in vitro and in vivo data indicated that we could constrain payload production driven by the experimental promoters 2b and 2b2b to NKX2-1-high human NSCLC cell lines and predominantly to NKX2-1-high tumors. We next replaced the Luc2 reporter with a therapeutic payload to test the anti-tumor efficacy of this strategy in vivo. The therapeutic payload consisted of an anti-PD-L1/CD3 bi-specific T cell engager (BiTE) and human IL-15, separated by a P2A linker. PD-L1/CD3 BiTEs activate cytotoxic T cells via the CD3 complex and simultaneously prevent PD1-mediated immune suppression while IL-15 promotes immune cell proliferation and results in solid tumor regression in vivo and in patients. There is evidence that NKX2-1-positive and PD-L1-positive NSCLC is more susceptible to anti-PD-L1^30–34^. We generated a construct using previously described sequences for a human PD-L1/CD3 BiTE and hIL-15^50^ under the control of the constitutive CMV promoter (**Supplemental Figure 6A**). In preliminary in vitro tests, we observed that NSCLC cells electroporated with this construct successfully secreted BiTE and IL-15 into culture media and that the BiTE molecule can bind PD-L1 positive cancer cells. Peripheral blood mononuclear cells (PBMCs) co-cultured with the BiTE/IL-15-expressing cancer cells become activated and are cytotoxic towards these cancer cells (**Supplemental Figure 6B - 6E**). We replaced the CMV promoter with the NKX2-1-reponsive promoter (2b2b) upstream from the BiTE/IL-15 sequence and had it packaged into AAV9 (**Figure 5A**). (These experiments began before we had tested the miR122 liver detargeting strategy shown in Figure 4, therefore the miR122 targeting sites are not included in the therapy constructs.) We used a humanized mouse model where immune-deficient NSG mice are engrafted with human PBMC and human tumors and can be used to study the effect of an immunotherapy on the human immune system’s ability to control human cancer cell growth. NSG mice bearing H441 subcutaneous tumors were simultaneously treated with a systemic dose of therapeutic AAV9 (at 1E11 or 1E12 vg/mouse) and an intraperitoneal dose of human PBMC (1E7 cells/mouse) (**Figure 5B**). A control group was administered with PBMC only and no AAV9. By tumor volume, we observed a moderate delay in tumor growth in the high dose treatment group (1E12 vg/mouse) compared to the low dose (1E11) and PBMC only groups (**Figure 5C**). Engrafted mice did not display symptoms of graft versus host disease (GvHD), such as bodyweight loss, that can occur with the administration of human PBMC (**Figure 5D**). Measurement of liver enzyme ALT showed no significant toxicity (**Figure 5E**). We observed increased spleen weight in the high dose therapy group (**Supplemental Figure 7B**). Samples of plasma and tumor extracts taken at endpoint showed elevated levels of human IL-15 in circulation and in tumor with high dose of therapy, indicating successful expression of the therapy payload from the experimental promoter in vivo (**Figure 5F**). Tumors were processed to isolate tumor infiltrating lymphocytes (TIL) for flow cytometric analysis. The remaining tumor cells were stained and analyzed by flow cytometry. We observed elevated His-tag signal (indicating BiTE bound to the tumor cells) compared to the PBMC only group (**Figure 5G**). To try and increase efficacy, we repeated the therapy experiment with a single intratumoral injection of the therapeutic AAV9 under the 2b2b promoter and observed a delay in tumor growth but with no greater effect than with systemically administered therapy (**Supplemental Figure 8**).

**Figure 5:**
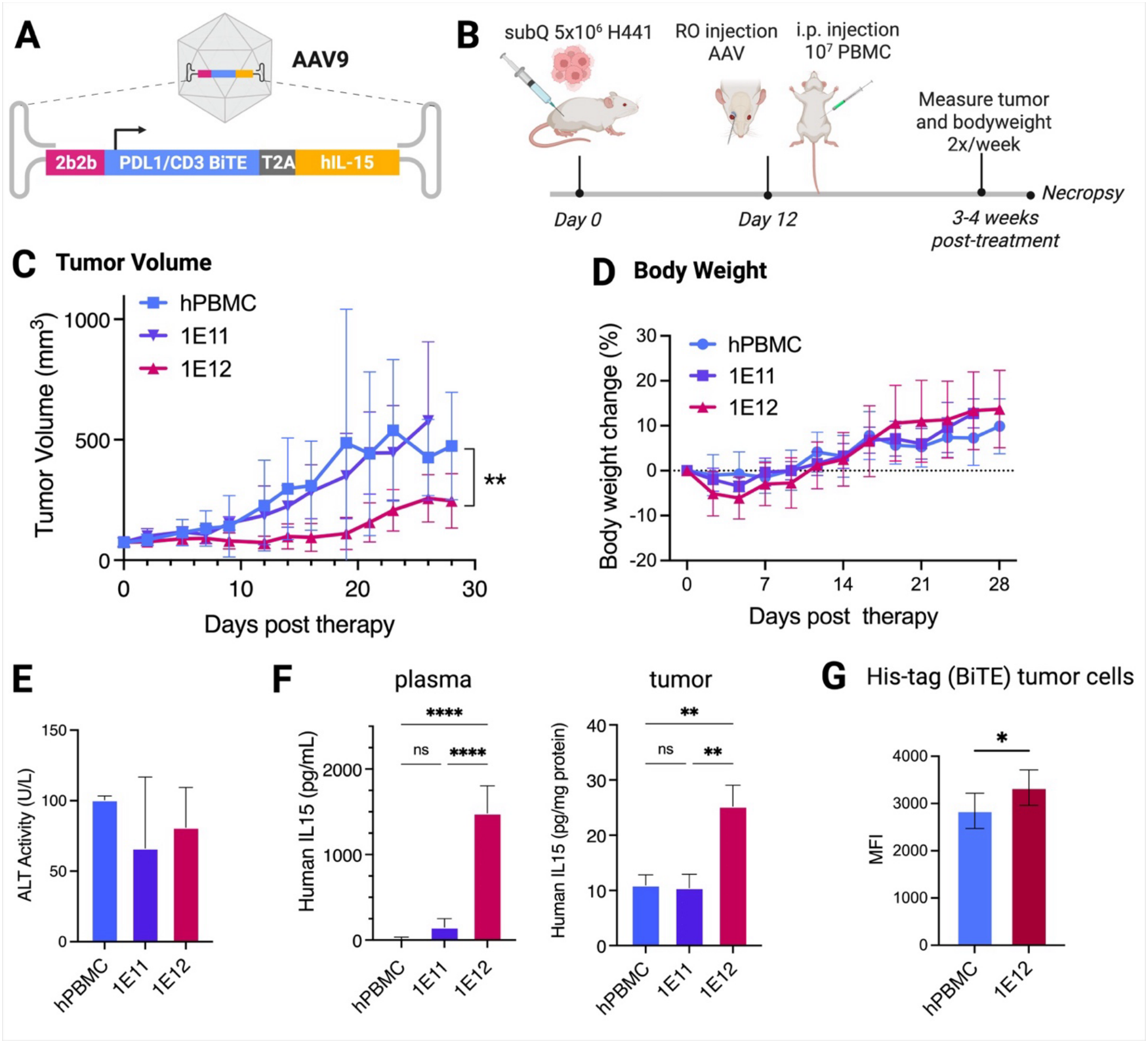
BiTE/IL-15 therapy under the NKX2-1-responsive promoter and delivered systemically by AAV9 results in delayed and reduced tumor growth at high dose. 5A: schematic of therapeutic transgene (anti-PDL1/anti-CD3 BiTE and hIL-15) under experimental promoter (2b2b) packaged in AAV9. 5B-C: Female NSG mice (n=6/group) were inoculated subcutaneously with 5E6 H441 cells. When the tumors measured 100 mm3, mice were treated with hPBMC only or hPBMC + AAV9 containing BiTE/IL-15 therapy under control of the experimental 2b2b promoter, at two doses (1E11 or 1E12 vg/mouse). hPBMC were administered intraperitoneally and AAV9 was administrated systemically (retro-orbitally). Tumors were measured twice per week. Data represent the mean (SD) (Welch’s t test for hPBMC vs. 1E12; **p=0.0061). 5D: Mice were weighed twice per week. Body weight change (%) is shown for the three groups. 5E: ALT activity assay using plasma from mice in each of the treatment groups: hPBMC alone, 1E11 vg AAV9, and 1E12 vg AAV9 (blue, purple, and magenta, respectively). 5F: hIL-15 levels measured by ELISA in plasma (left) and tumor extract (right) from mice at end point (d29 post-therapy) from each group. Data represent the mean (SD) (one-way ANOVA with Tukey’s multiple comparisons test; ****p<0.0001; **p=0.003; ns not significant). 5G: Tumor cells isolated from mice in hPBMC alone and 1E12 vg AAV9 groups (blue and magenta, respectively), stained with anti-His tag antibody to detect BiTE bound to tumor cells and analyzed by flow cytometry. MFI is shown and data represent the mean (SD) (Welch’s t test; *p=0.0463).

We isolated lymphocytes from tumors, lung, and spleen of mice that received systemic therapy (PBMC only control and high dose (1E12) groups) and stained for markers of lymphocyte identity and activation (**Figure 6**). We were able to obtain at least 10,000 live CD45+ cells for analysis from most samples, indicating successful engraftment of the human PBMC (**Supplemental Figure 9**). There was an increase in CD4+ T cells (from 40.0% to 73.6%) and a decrease in CD8+ T cells (from 46.8% to 17.9%) in the high dose group (1E12) versus the control group (PBMC only) only in the tumor infiltrating lymphocytes (TIL), not in lymphocytes isolated from the lung or spleen (**Figure 6A**). tSNE projection of the complete flow cytometry results from all tissues and treatment groups for each antibody panel in **Figure 6B and C** (surface markers and cytokine panel, respectively) showed that the change was phenotypic. Treated and control cells occupied partly distinct regions of both maps, most clearly among tumor-derived cells. We overlaid the markers on the same maps. The two main lobes of each map corresponded to CD4+ and CD8+ T cells and CD69, PD-1, granzyme B, TNF-α and Ki-67 localized to distinct regions (**Figure 6D, E; additional markers shown in supplemental**). We quantified markers per animal, which broke the effect down into four factors. Cytotoxic granule content declined specifically in treated tumors: granzyme B declined in CD8+ T cells and in CD4+ T cells, with no significant change in lung or spleen (**Figure 6F, J**). However, TNF-α expression increased in treated tumor CD4+ T cells when stimulated, and in both CD4+ and CD8+ subsets in treated lung (**Figure 6G, K**). Treated tumor CD4+ T cells appeared activated but not exhausted, with CD69 increasing and PD-1 decreasing (**Figure 6H, I**); PD-1 also decreased in spleen. The same pattern was not recapitulated in the lung CD8+ T cell subset, in which CD69 expression decreased (**Figure 6L, M**). There was no increase in proliferation, with Ki-67 levels unchanged in tumor and lower in lung and spleen CD4+ T cells (**Supplemental Figure 11**).

**Figure 6:**
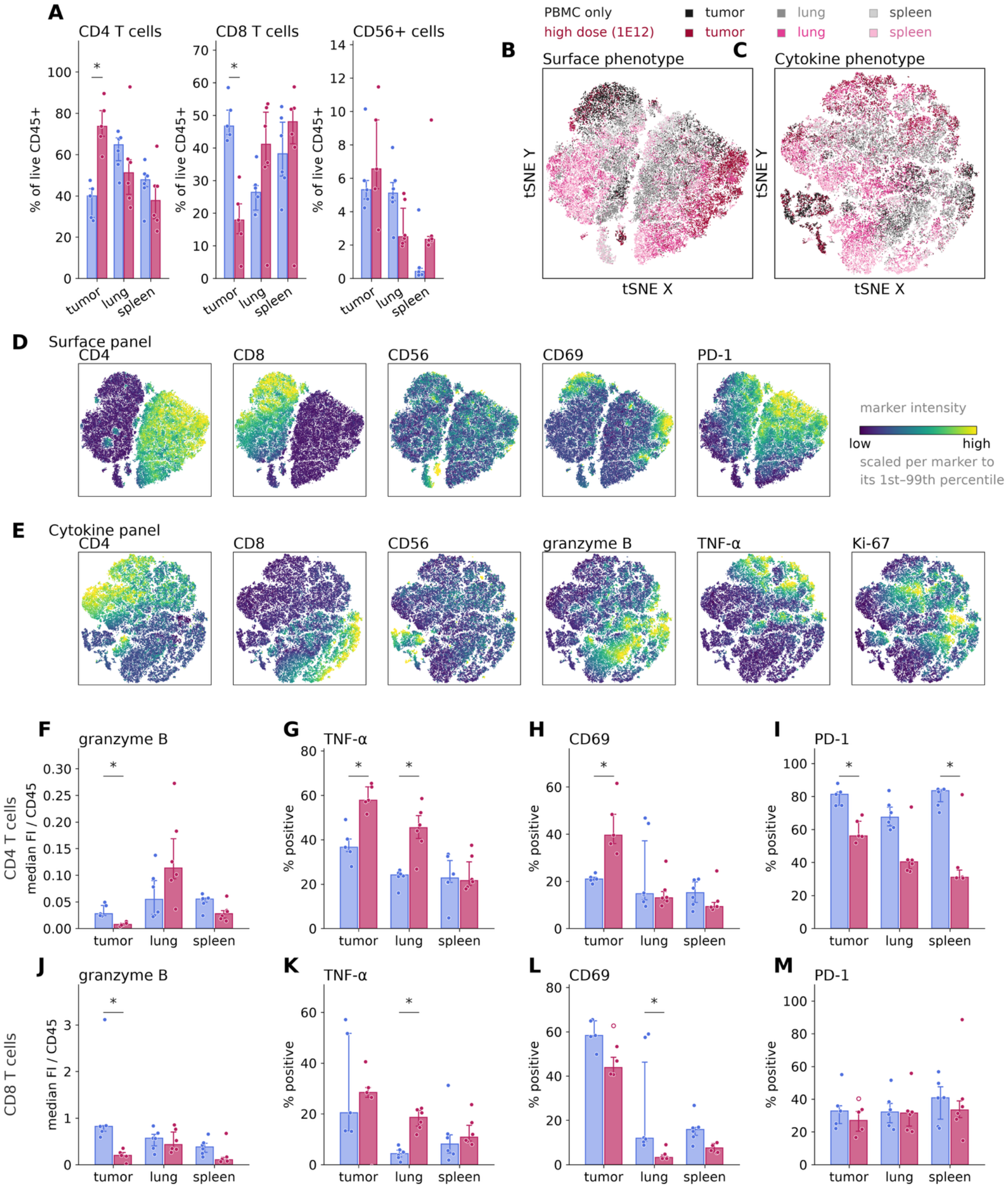
Flow cytometry analysis of immune cells isolated from tumor, lung, and spleen shows treated tumors contain a CD4+ enriched T cell population. Lymphocytes were isolated from subcutaneous tumors, lungs, and spleens from mice (n=6/group) inoculated subcutaneously with 5E6 H441 cells and treated with hPBMC only or hPBMC + AAV9 containing BiTE/IL-15 therapy under control of the experimental 2b2b promoter, (1E12 vg/mouse). hPBMC were administered intraperitoneally and AAV9 was administered systemically (retro-orbitally). Isolated lymphocytes were analyzed by flowcytometry. 6A: CD4 T cell, CD8 T cell and CD56+ cell frequencies in tumor, lung and spleen (percentage of live human CD45+ lymphocytes). CD4+ and CD8+ were measured in the surface panel; CD56+ cells were measured in the unstimulated cytokine aliquot, where CD56 had a brighter conjugate, and were gated on live CD45+. n = 6 mice per group for lung and spleen and n = 5 for tumor, two tumor samples were excluded because their human CD45 gate did not contain a positive population. Benjamini-Hochberg correction was applied across the nine comparisons in this panel, independently of the families used for (F-M). 6B, C: t-SNE of live human CD45+ lymphocytes from all samples of both groups, fitted once per antibody panel and colored by treatment condition and tissue: surface panel (b; 67,820 cells, 34,000 control and 33,820 treated) and cytokine panel, stimulated aliquots only (c; 68,000 cells, 34,000 and 34,000). CD45 and CD3 were excluded from the embeddings. 6D, E: The same projections colored by the intensity of a single marker, scaled to that marker’s 1st–99th percentile across all plotted cells: surface panel (D) and cytokine panel (E). Complete marker sets are shown in Supplemental Figures S10 and S12. 6F–I: CD4+ and (J-M) CD8+ T cells. Granzyme B is shown as median fluorescence intensity normalized to CD45 median fluorescence intensity in the same tube; TNF-α as % positive after subtraction of each mouse’s unstimulated aliquot; CD69 and PD-1 as % positive on a per-sample threshold. The same comparisons for every marker are shown in Supplemental Figures S11 and S13. In (A) and (F-M) bars are medians and whiskers the interquartile range (25th to 75th percentile); medians and interquartile ranges are used throughout because several distributions are right-skewed. Points are individual mice, and open circles mark samples excluded for fewer than 100 events in the subset gate. Two-sided Mann-Whitney tests on per-mouse values with Benjamini-Hochberg correction applied across the corresponding supplemental figure; q-values are carried from those families, *q < 0.05.

To understand the effect of the therapy on gene expression at a global level in the tumors, we conducted bulk RNAseq on tumor samples from the three groups: PBMC alone (control), low dose (1E11), and high dose (1E12) therapy (**Figure 7**). Analysis was restricted to human reads by alignment to a concatenated human (GRCh38/hg38)-mouse (GRCm39/mm39) genome (fraction of human and mouse reads in each sample are shown in **Supplemental Figure 12**; details in Methods). These reads are derived from both the H441 tumor cells and human immune cells from the humanized model. There were more differentially expressed genes (DEGs; padj < 0.05 and log2 fold change > 1) in the low dose (BiTEs 1E11) vs PBMC comparison (63 total, 17 up in BiTEs, 46 up in PBMC) than in the high dose (BiTEs 1E12) vs PBMC comparison (7 total, 2 up in BiTEs, 5 up in PBMC). There was considerable sample variability; apparent in the PCA plots in **Supplemental Figure 13**. Despite this heterogeneity, hallmark gene set enrichment analysis showed signatures that differentiated between treatment and control at both doses. IFN-α response, IFN-γ response, and allograft rejection were the only gene sets significantly enriched in the PBMC-only group in both comparisons (**Figure 7A**, purple), with IFN-α response having the highest normalized enrichment score of any set. 6 pathways were enriched in the low dose (1E11) group versus the control, and 34 pathways were enriched in the high dose (1E12) versus the control group (**Figure 7A, blue**).

**Figure 7:**
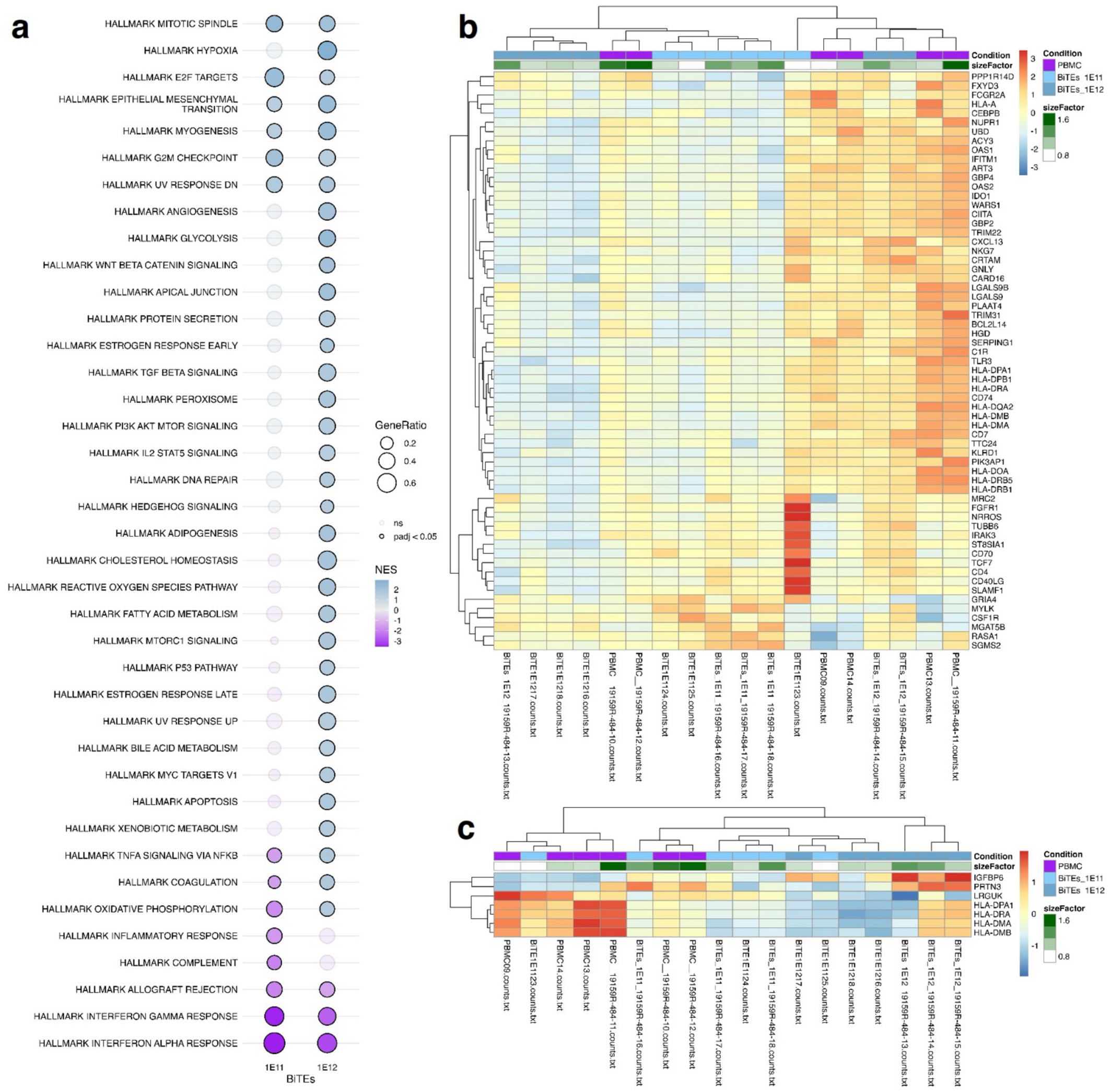
Hallmark pathway analysis and differentially expressed genes (DEGs) in tumors from mice treated with PBMC only, BiTE/IL-15 therapy delivered by AAV9 (1E11), or AAV9 (1E12). 7A: MSigDB Hallmark gene sets that are significant in either the 1E11 or 1E12 dose. Negative normalized enrichment scores (NES, purple) are enriched in the PBMC condition in both comparisons, positive scores (NES, blue) are enriched in the BiTEs conditions. Black outlined circles indicate statistically significant pathways (padj < 0.05) and transparent circles were not significant in their respective comparisons. Full list of pathways in supplemental data. 7B: All significant DEGs (63) (padj > 0.05, |log2FC| > 1) in the BiTEs 1E11 vs PBMC comparison with genes joined to display z-scores for all samples. 7C: The 7 significant DEGs in the BiTEs 1E12 vs PBMC with genes joined across all samples.

The significant DEGs for the low dose group (1E11) and high dose (1E12) are shown in heatmaps in **Figure 7B and 7C**, respectively, and in Supplemental **Figure 14**. The 46 genes higher in the PBMC-only group compared to the low dose are part of interferon-stimulated and antigen-presentation gene sets: OAS1, OAS2, IFITM1, GBP2, GBP4, TRIM22, WARS1 and IDO1, together with HLA-A, CIITA, CD74 and the HLA class II genes, and alongside markers of cytotoxic lymphocytes (GNLY, NKG7, KLRD1, CRTAM, CD7) and CXCL13 (**Figure 7B**). Four of the class II genes (HLA-DPA1, HLA-DRA, HLA-DMA, HLA-DMB) were also among the 7 significant DEGs at the high dose, again higher in the PBMC-only group (**Figure 7C**), making MHC class II the only gene set reproduced across both doses. At the high dose (1E12), 34 of 39 hallmark sets were significantly enriched (**Figure 7A, blue**), including hypoxia, glycolysis, angiogenesis, EMT, apoptosis, p53 pathway, MYC targets and TNFA signaling. Only 7 genes were significantly different at the high dose compared to the PBMC only group, and of those, IGFBP6 (Insulin-like growth factor-binding protein 6) and PRTN3 (Proteinase 3) were higher in the treated tumors (**Figure 7C**). Both genes encode proteins associated with myeloid activation^51–55^. A limitation to the ability to interpret our results is that the samples contained tumor cells and human immune cells due to the model, meaning we cannot attribute the differential gene expression to one cell type. The transcriptomic analysis of the tumors suggests that the promoter-restricted, AAV9-delivered BiTE/IL-15 therapy payload produces a measurable, dose-dependent global change in the human reads from the tumors.

Precision-cut tissue slices from NKX2-1+ patient lung tumor and normal lung are successfully transduced ex vivo by AAV9, and reporter and therapy payloads are expressed under the 2b2b promoter.

We wanted to test whether the experimental promoter is active in primary human NSCLC NKX2-1+ tumor and normal human lung tissue. We cultured precision-cut slices of patient tissue samples with AAV9 to deliver the GreenLantern (GL) fluorescent reporter. Slices of both tissues remained metabolically viable over 21 days of culture (**Supplemental Figure 17**). Transduction experiments were read at day 5 of culture. GreenLantern expression under the CAG promoter was evident by confocal microscopy and plate reader (**Figure 8A–8B**). The constitutive CAG promoter was active in both tissues and was higher in normal lung than in tumor. We delivered the same reporter under the experimental 2b2b promoter. By confocal microscopy, GL+ cells were sparsely scattered through the tumor slices and often coincided with cells positive for nuclear NKX2-1 staining, whereas in normal lung slices the 488-channel signal was weaker and fibrillar (and appeared to be associated with autofluorescence in collagen-like fibers and was present in untransduced lung tissue), following airway and vascular walls rather than filling cells (**Figure 8C**). Untransduced tumor slices scanned in the same channels are shown in **Supplemental Figure 18**. By plate reader, 2b2b-driven GL was detectable above untreated slices in both tissues, while much lower expression than with the CAG promoter (note the difference in y-axis scale between the two graphs, 3×10¹⁰ for CAG versus 8×10⁹ for 2b2b). However, the 2b2b promoter gave higher signal in tumor than in normal lung (mean difference 2.90×10⁸, p<0.0001) (**Figure 8D**). Reporter signal from the normal lung slices may be due to the presence of AT2 cells (which are NKX2-1+)^14^. CAG-driven reporter expression was higher in normal lung than in tumor. So the tumor-preferential 2b2b signal cannot be explained by greater vector access to tumor tissue.

**Figure 8:**
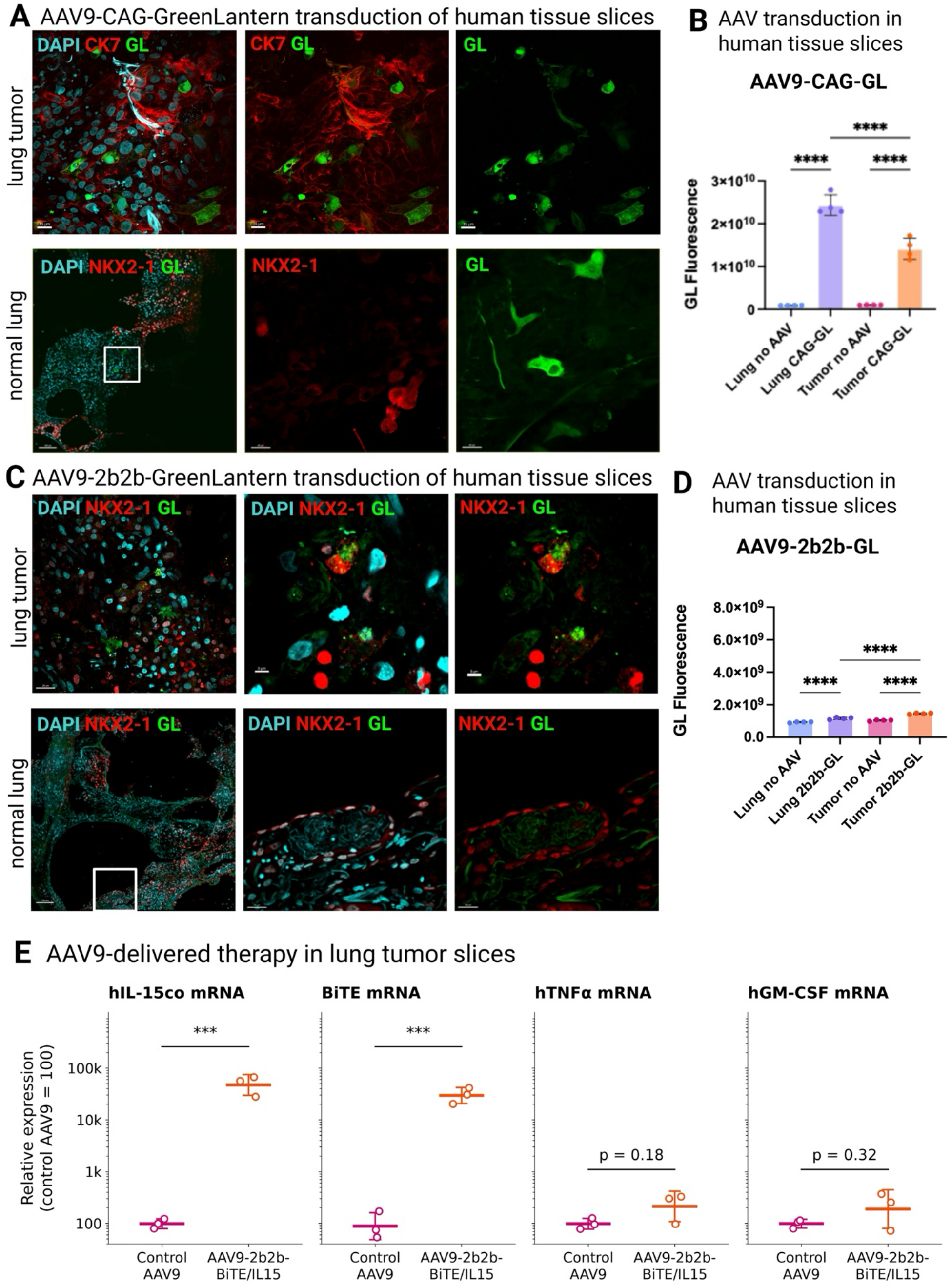
AAV9 transduces human precision-cut NSCLC tumor and normal lung slices ex vivo, and both a reporter and the BiTE/IL-15 payload are expressed from the 2b2b promoter. Precision-cut slices (350 µm) of human lung tumor and normal lung were cultured with AAV9 at 1E11 vg per well for 4–5 days. 8A: Immunofluorescence of patient lung tumor (top) and normal lung (bottom) slices at day 5 after treatment with AAV9-CAG-GreenLantern. Tumor slices were stained for DAPI (cyan), CK7 (red) and GreenLantern (GL, green), and the same field is shown as the three-color merge (left), CK7 with GL (middle) and GL alone (right). Normal lung slices were stained for DAPI (cyan), NKX2-1 (red) and GL (green); the boxed region of the overview (left) is shown as NKX2-1 (middle) and GL (right) alone. Scale bars, 15 µm (tumor) and 100 µm and 20 µm (normal lung). 8B: GL fluorescence measured by plate reader in normal lung and tumor slices, untreated or treated with AAV9-CAG-GL. Data represent the mean (SD) (n=4 wells per condition) (ordinary one-way ANOVA, p<0.0001, with Tukey’s multiple comparisons test, 6 comparisons per family, α=0.05; ****p<0.0001 for each comparison marked; untreated lung versus untreated tumor was not significant, p=0.9997). 8C: Immunofluorescence of patient lung tumor (top) and normal lung (bottom) slices at day 5 after treatment with AAV9-2b2b-GreenLantern. Slices were stained for DAPI (cyan), NKX2-1 (red) and GL (green). The overview is shown at left, a higher-magnification field of the boxed region as the three-color merge (middle), and NKX2-1 with GL from that same field (right). Scale bars, 20 µm and 5 µm (tumor overview and higher-magnification fields) and 100 µm and 20 µm (normal lung overview and higher-magnification fields). 8D: GL fluorescence measured by plate reader in normal lung and tumor slices, untreated or treated with AAV9-2b2b-GL. Data represent the mean (SD) (n=4 wells per condition) (ordinary one-way ANOVA, p<0.0001, with Tukey’s multiple comparisons test, 6 comparisons per family, α=0.05; ****p<0.0001 for each comparison marked; two further comparisons reached significance but are not marked, untreated lung versus untreated tumor *p=0.0166 and lung 2b2b-GL versus untreated tumor **p=0.0055). 8E: Relative expression of the AAV9-delivered payload and of endogenous TNFα and GM-CSF in patient tumor slices treated with AAV9-2b2b-BiTE/IL-15 or a control AAV9, measured by RT-qPCR and normalized to RPL37. Payload transcripts were detected with primers specific for the codon-optimized hIL-15 sequence (hIL-15co) and for the BiTE sequence, distinguishing the delivered transcripts from endogenous IL-15. Expression is relative to control AAV9-treated slices (set to 100) and is shown on a log10 axis. Symbols are the three individual slices, the horizontal line is the geometric mean and error bars span the geometric mean multiplied and divided by the antilog of the SD of the log2 values. Geometric means (control, treated) are 98.5 and 47,087 for hIL-15co, 88.2 and 29,496 for BiTE, 98.1 and 212.2 for hTNFα and 98.8 and 189.2 for hGM-CSF (n=3) (unpaired t test with Welch’s correction on log2-transformed values, two-tailed; hIL-15co ***p=0.0003; BiTE ***p=0.0005; hTNFα p=0.18; hGM-CSF p=0.32).

We treated NSCLC tumor slices with the same AAV9 harboring the BiTE/IL-15 immunotherapy under the 2b2b promoter as used in Figure 5. We extracted RNA and detected expression of the AAV-delivered payload with RT-qPCR, using primers for the codon-optimized hIL-15 sequence to differentiate from endogenous IL-15, and primers for the BiTE sequence (**Figure 8E**). This indicates successful production of the immunotherapeutic molecules in the patient tumor from the experimental promoter. Relative to control AAV9-treated slices, both payload transcripts were induced by more than two orders of magnitude: 478-fold for hIL-15co (***p=0.0003) and 334-fold for BiTE (***p=0.0005; n=3 slices per group). We then asked whether transgene transcription was accompanied by a change in secreted proteins. We measured 48 cytokines and chemokines in the culture media of tumor slices from the same patient after 5 days of culture (**Supplemental Figure 19**). There was minimal detectable difference in the analyte content of the supernatants, but the experiment is limited by n=2 and slice-to-slice variation. Secreted total IL-15 (endogenous and transgene-supplied) was unchanged despite the induction of the coIL-15 payload transcript measured by RT-qPCR. Secreted protein levels of GM-CSF trended up and TNFα trended down. However, RT-qPCR for the endogenous cytokines were measured in the same slices and both trended upward (TNFα: 2.2-fold, p=0.18 and GM-CSF:1.9-fold, p=0.32), but neither change reached significance (**Figure 8E**).

## DISCUSSION

In vivo gene therapies are now a reality for monogenic diseases, with FDA-approved, AAV-based, systemic therapies for spinal muscular atrophy, Duchenne muscular dystrophy, and hemophilia. However, this therapeutic strategy is only just starting to break through to the cancer therapy space^56–61^. Current FDA-approved gene therapies for cancer are only for ex vivo editing of immune cells. In vivo gene therapies for cancer are in multiple trials with encouraging results and focus on oncolytic viruses (e.g. NCT04452591 in bladder cancer)^62^ or lipid nanoparticles for delivery, with payloads including suicide gene approaches (e.g. NCT03603405 in glioblastoma and pancreatic cancer), immune-stimulatory molecules, and tumor-suppressor gene replacement (e.g. NCT04486833, NCT05703971 in NSCLC and SCLC)^63^ encoded either by DNA or RNA. Tools for systemic gene delivery to patients are quickly becoming more sophisticated, safer, and more tunable. In this study, we combined components of a clinically viable gene therapy platform (AAV delivery) with established therapy molecules (anti-PD-L1/CD3 BiTE + IL-15) and with promoter design to confine payload production to cancer cells expressing high levels of a lung cancer-specific transcription factor, NKX2-1. We combined gene therapy and immunotherapy strategies in a cancer context to exploit a lineage-specific TF dependency and achieve a therapeutic effect in vivo with a first-generation promoter. Our approach could be incorporated into other delivery strategies, different cancer types, or with a redosable vector.

Promoter-based transcriptional targeting for gene therapies has been explored more for organ-specific promoters such as liver, heart, or kidney^64–66^. Some examples of cancer-specific promoters investigated in early gene therapy approaches two decades ago used promoters for Cox-2^67^, hTERT^68^, PEG-3^69^, ran, brms1, and mcm5^70,71^. These approaches were pre-AAV and used adenovirus vectors for delivery. Additional approaches used non-viral transfection methods that were not easily translatable to the clinic at the time. Few groups have exploited oncogenic lineage TF activity to achieve tumor-restricted expression with contemporary systemic gene delivery tools. Transcription factors have typically been targeted directly, with inhibitors of transcriptional activity or by promoting their degradation by recruiting an E3 ubiquitin ligase^72^. We chose to begin our investigation with the phenomenon of NKX2-1 overexpression and dependence in NSCLC adenocarcinoma in part because of its frequent overexpression and use as a diagnostic marker. However, as NSCLC tumors progress to later stages, during which they may become more plastic or transformed, there is documentation that NKX2-1 expression is often downregulated, resulting in a loss of lineage identity and gaining a more stem-like, therapy-resistant phenotype^73–75^. The overexpression and then loss of NKX2-1 seems to be tied to the driver mutation-specific context of the tumor. For example, in EGFR-mutant NSCLC, NKX2-1 is an oncogene, maintains lineage identity, and is needed for survival; whereas in KRAS-mutant tumors, NKX2-1 appears to suppress invasion and metastasis^40,76^. As the tumor transforms and can withstand the loss of NKX2-1, a more mesenchymal, EMT-like phenotype develops. With the loss of NKX2-1, other lineage-defining TFs are often upregulated, resulting in reprogramming of the cell by sequential lineage transcription factor switching, each of which could then be targeted to drive production of a therapy with our approach^5,11,77–82^. Beyond lung cancer, there is extensive documentation of re-expression or overexpression of other developmental TFs in a wide spectrum of cancers of different origins ^2–6^, providing compelling evidence to move this investigation in multiple directions past the NKX2-1/NSCLC context. NKX2-1 in NSCLC is just one example of a cancer’s dependency on an aberrantly, overexpressed transcription factor. Our approach could thus be applied to others, such as TP63 in basal-like PDAC^83^, PAX8 in ovarian cancer^84^, and FOXA1 in ER+ breast cancer^85^ and AR-dependent prostate cancer^86^.

Originally, we focused this project on developing a method to control therapeutic transgene expression, with the idea that this control is agnostic to the therapy payload itself and to the mechanism of delivery. However, our findings here indicate that the strength of the promoter and its level of specificity will influence the choice of therapeutic payload. The mechanism of action of the payload should inform the strategy for transcriptional control. Here, the therapeutic agents were secreted by the tumor cells (and potentially the liver), where they could bind to other tumors cells and immune cells within the tumor microenvironment. The potential resulting bystander effect means it is not crucial for every tumor cell to be transduced by the therapeutic AAV. We observed phenotypic changes in tumor infiltrating lymphocytes within treated tumors, with a surface phenotype and cytokine profile suggesting they had been engaged. Effects were mostly in the tumor, with some cytokine changes in lung-derived lymphocytes (where there is some NKX2-1 expression), indicating that the expression of the payload was confined and effects were seen where expression was expected. The transcriptional profile of treated tumors at endpoint showed a reduction of immune signatures in treated tumors than in PBMC-only controls at both doses. One possible explanation is constant AAV-driven therapy expression: a single dose results in continuous BiTE and IL-15 expression in a transduced NKX2-1-high cell for the duration of the experiment. Continuous exposure to BiTE and IL-15 is known to result in T and NK cell exhaustion^87,88^. This suggests that pairing a cancer-specific promoter with an inducible or self-limiting element, may be necessary to sustain the tumor growth inhibition we observe with our chosen payload. Cripe et al., used AAV systemically in a leukemia model to express an anti-CD19/anti-CD3 BiTE as an alternative to CAR-T cell therapy^89^. In their study, a single dose of AAV resulted in long-lasting production of therapy under a strong constitutive promoter (CAG), which they controlled with an inducible system. A cancer-specific promoter in such a setting could allow for longer “on” periods, if necessary, while avoiding excessive therapeutic expression and collateral effects in non-target tissues. The enrichment of hypoxia and glycolysis signatures that we observe in high-dose tumors, is consistent with a microenvironment that inhibits immune cell effector function. Of the two genes higher in the high-dose group, IGFBP6 has been shown to induce degranulation and act as a chemotactic for T cells^90^. PRTN3 is a serine protease that contributes to the regulation of inflammatory and immune responses. IGFBP6 is also downregulated in patient samples of NSCLC^91^, and overexpression in NSCLC cells and xenografts induced programmed cell death and inhibited tumor growth^92^. Additional studies with earlier and serial sampling rather than a single endpoint, and ideally single-cell RNAseq, would be necessary for further interpretation of these results. A limitation of the therapy experiment is that it did not include an AAV9 vector-only control group, so effects of vector exposure and payload expression are confounded. The two treatment groups received the same vector but different doses. Payload detection and tumor growth inhibition was observed only at the higher dose, suggesting that the therapeutic effect was associated with the level of payload expression rather than AAV9 exposure. The direction of the transcriptomic changes also supports an effect due to therapy payload rather than a vector effect as AAV capsid and vector genome often induce IFN-I response^93^, whereas IFN-α response, IFN-γ response, and allograft rejection signatures were lower in treated tumors than in PBMC-only controls at both doses. However, we cannot discount the possibility that vector dose contributed to the hallmark signatures enriched only at 1E12.

Our findings suggest that using the defining transcription factor of a cancer cell line and its endogenous function to drive gene expression as a starting point to design tumor-confined expression of a gene therapy payload is a possible strategy. There are advantages to delivering immunotherapeutic molecules encoded in DNA rather than as purified proteins. Producing the molecules in situ overcomes manufacturing constraints and drug administration challenges. Our therapeutic efficacy studies indicate some success in delaying tumor growth, with a single dose, minimal toxicity, and immune modulation within the TME. Further optimization is needed to achieve better, longer-lasting tumor control. Combining promoter design with miRNA regulation of transcripts reduced the off-tumor expression we observed in the liver. Gene therapy constructs could use both mechanisms of gene regulation together. We translated our approach to human patient tumor samples in preliminary ex vivo precision-cut tissue slice experiments. This platform could support further work testing optimized variations of similar therapies in a more translationally relevant context.

## MATERIALS AND METHODS

### Cell lines and culture

The NCI-H441, and BEAS-2B cell lines were purchased from the MUSC Tissue Culture Facility Shared Resource. The HCC2935, NCI-H1573, NCI-H838, NCI-H2087, and NCI-H1155 cell lines were purchased from the American Type Culture Collection (ATCC, Manassas, VA). The A549 and H358 cell lines were already maintained the in laboratory. All cancer cell lines were cultured in RPMI 1640 with L-Glutamine (Corning, Durham, NC), supplemented with 10% Fetal Bovine Serum (VWR, Radnor, PA). The BEAS-2B cell line was cultured in BEGM® Bronchial Epithelial Cell Growth Basal Medium supplemented with BEGM® Bronchial Epithelial Cell Growth Medium SingleQuots® Supplements and Growth Factors (CC-4175) (Lonza, Basel, Switzerland). HEK293FT cells (human embryonic kidney cell line) were a gift from Dr. de Cubas and were cultured in RPMI with 10% FBS. All cell lines were tested for mycoplasma and found to be negative (Lonza kit).

### DNA plasmids and construction

The pNL1.1 and pGL4.53 DNA plasmids were purchased from Promega (Madison, WI). SFTPB Promoter reporter was purchased from Addgene (a gift from David Mu, Addgene plasmid # 88868; http://n2t.net/addgene:88868; RRID:Addgene_88868, Watertown, MA) and the promoter region (993 bp) was subcloned into pNL1.1 via restriction enzyme digests with Sac1-HF and HindIII-HF (New England Biolabs, Ipswich, MA). QIAquick Gel Extraction kit (Qiagen, Hilden, Germany) and Quick Ligation™ Kit (New England Biolabs, Ipswich, MA) were used. Human NKX2-1 and mouse *NKX2-1* DNA plasmids (OHu22673D *NKX2-1*(NM_001079668.3) ORF Clone and OMu22737D Mouse *NKX2-1*(NM_009385.3) ORF Clone) were purchased from Genscript (Piscataway, NJ). DNA plasmids were transformed in Max Efficiency DH5α Competent cells (Thermo Fisher Scientific, Waltham, MA), propagated in Luria Broth, and purified using QIAGEN midi-prep kits (Hilden, Germany). DNA concentration was measured on the NanoDrop One. SFTPB promoter variants were generated using PCR cloning with AmpliTaq Gold™ 360 Master Mix (Thermo Fisher) or using the Q5® Site-Directed Mutagenesis Kit to delete desired regions, New England Biolabs (Ipswich, MA). The human PD-L1/CD3 BiTE (scFvs against PD-L1 and CD3) and IL-15 sequences were obtained from publicly available Patent No.: US11,078,280 B2 and were synthesized and cloned into an expression vector under the control of the constitutive CMV promoter by VectorBuilder Inc. (Chicago, IL). All plasmids were verified with Whole Plasmid Sequencing with Eurofins Genomics (Louisville, KY).

### Lentivirus production and transduction

The lentiviral plasmids psPAX2, pMD2.G, and dTomato transfer plasmid in the lentiGuide backbone were gifts from the Dr. de Cubas laboratory at MUSC. Lentivirus was produced by transient transfection in HEK293FT cells. On day 1, cells were plated at 9.5 x 10^5^ per well in a 6 well plate to achieve 50-60% confluency the next day. The following day, cells were transfected with lentiviral plasmids using Lipofectamine 2000, Invitrogen (Carlsbad, CA) in Optimem. Media was changed at 6 hours post-transfection and virus supernatant was collected and cleared at 48 hours. To generate dTomato-expressing H441 and A549-*NKX2-1*-KO cell lines, 200,000 cells were resuspended in 1 ml virus supernatant and 8µg/mL polybrene and a spin infection was conducted in a 24 well plate for 1.5 hours at 3000 rpm and 32°C. 1 mL of fresh complete media was added, and cells were cultured for 2 days before adding hygromycin selection antibiotic.

### Real-time RT-PCR

Cell lines: RNA was extracted using the RNeasy Plus Mini Kit (ID 74134) followed by cDNA synthesis using iScript™ gDNA Clear cDNA Synthesis Kit (BioRad). *NKX2-1* and GAPDH mRNA levels were measured using SsoAdvanced Universal SYBR Green Supermix and run on the BioRad CFX96 Real Time System (Bio-Rad, Hercules, CA) or with the QuantiNova SYBR Green RT-PCR Kit (ID 208152), QIAGEN (Venlo, Netherlands), and run on the QuantStudio Real-Time PCR System, Applied Biosystems (Thermo Fisher Scientific, Waltham, MA). Relative mRNA expression was determined using the ΔΔCt method.

DNA copy number: Genomic DNA was extracted using the DNeasy Blood and Tissue Kits for DNA Isolation. Real time PCR was performed as previously described^22^. A standard curve was created of Luc2 PCR reactions containing 10, 100, 1,000, 10,000, 100,000, and 1,000,000 copies of Promega pGL4 plasmid.

Luc2 mRNA in mouse tissues: RNA was extracted using the RNeasy Plus Mini Kit (ID 74134) followed by cDNA synthesis using iScript™ gDNA Clear cDNA Synthesis Kit (BioRad). Luc2 and ß-actin mRNA levels were measured using SsoAdvanced Universal SYBR Green Supermix and run on the BioRad CFX96 Real Time System. Relative mRNA expression was determined using the ΔΔCt method.

*NKX2-1* mRNA in mouse tissues: RNA was extracted using the RNeasy Plus Mini Kit (ID 74134) followed by cDNA synthesis using iScript™ gDNA Clear cDNA Synthesis Kit (BioRad). *NKX2-1* and ß-actin mRNA levels were measured using SsoAdvanced Universal SYBR Green Supermix and run on the BioRad CFX96 Real Time System. Relative mRNA expression was determined using the ΔΔCt method. The primer sequences are in **Supplementary Table 1**.

### Western Blotting and Immunohistochemistry

Protein lysates were extracted from cell pellets with NP40 Cell Lysis Buffer (FNN0021), Thermo Fisher Scientific (Waltham, MA), run on 10% SDS-PAGE gels, and transferred to nitrocellulose membrane. Membranes were blocked in 5% milk in TNET wash buffer for 1 hour before overnight incubation in primary antibody diluted in TNET wash buffer. Detection was performed with LI-COR IRDye 680RD or 800 RD Secondary Antibodies on the LI-COR Odyssey CLX (Lincoln, NE). Anti-TTF1 (NKX2-1) antibody (Wrab1231) was purchased from Seven Hills Bioreagents (Cincinnati, OH) and used at 1:5000. Anti-Actin antibody (A5441) was purchased from Sigma-Aldrich (St. Louis, MO) and used at 1:1000. Tissues were fixed in 10% neutral buffered formalin (Sigma-Aldrich) overnight at 4°C. Samples were embedded in paraffin, sectioned, and stained at the MUSC Histology & Immunohistochemistry Laboratory (HIL). Anti-TTF1 (NKX2-1) antibody (Wrab1231) was used at 1:1000.

### CRISPR-Cas9 gene knock out

A549 *NKX2-1* KO cells were generated in the lab using Gene Knockout Kit Multiplex sgRNA for *NKX2-1* and SpCas9 2NLS Nuclease from Synthego (Redwood, CA). The three sgRNAs used were: aagaugucagacacugagaa, cauggagggcggcggccucg, gacggcgccguggugcccca. Single cell clones with homozygous deletion of *NKX2-1* were selected, expanded, and verified using Synthego’s protocol for genotyping. PCR primers used were Forward Primer: CACTTACTGGCGGGGAAGC and Reverse Primer: CGGCGTTAAGGTAACACCAG. Primer used for sequencing the PCR product was CACTTACTGGCGGGGAAGCG. Primers were designed by Synthego. Editing efficiency was determined using Synthego’s Inference of CRISPR Edits (ICE) tool.

### Dual Luciferase assay

Dual luciferase assays to measure experimental promoter activity in cell lines were conducted with the Nano-Glo® Dual-Luciferase® Reporter system, Promega (Madison, WI). Experimental promoters were cloned into the promoterless pNL1.1 vector, upstream from Nanoluciferase reporter. The pGL4.53 vector, with Firefly luciferase under the PGK promoter was used as a control. Both plasmids were co-transfected into cells at a total of 50ng of DNA per well (25ng of each vector). Optimal amount and ratio of DNA vectors was determined by varying ratios of NanoLuc (pNL1.1) to PGK-firefly (pGL4.53). For electroporation, cells were harvested with trypsin, counted, washed 2x with PBS, and resuspended in Neon R buffer, and added to plasmid DNA to achieve 25 ng of each vector per well in a 96 well plate. Electroporated cells were plated at 5,000 cells per well in white opaque 96 well plates in culture media and cultured for 24-72 hours. Promega Nano-Glo protocol was followed, and plates were read on the SpectraMax iD5, Molecular Devices (San Jose, CA).

### Electroporation

Cells were harvested, counted, washed 2x with PBS and resuspended in R buffer before adding to tubes with plasmid DNA. Electroporation settings were optimized for all cell lines on the Neon Transfection System, Thermo Fisher Scientific (Waltham, MA). Settings that were used for each cell line are listed in **Supplementary Table 2**.

### Biotinylated DNA pulldown

To detect NKX2-1 interaction with the 2b promoter in vitro, the protocol from *Tsuji Y* was modified.^94^ Briefly, the promoter was amplified from the pNL1.1 plasmid containing the promoter using a biotinylated forward primer (Integrated DNA Technologies, Coralville, IA) and Q5 High Fidelity Polymerase (New England Biolabs, Ipswich, MA). Ten 50 µl PCR reactions were pooled and concentrated on an Amicon Ultra 0.5 ml 30K Ultracel membrane according to the manufacturer’s instructions (Millipore, Burlington, MA) and the concentration was measured with the NanoDrop. 800 µg of whole cell protein lysate (in NP-40 lysis buffer) was pre-cleared with 20 µl of washed Pierce™ High Capacity Streptavidin Agarose beads (Catalog # 20359, Thermo Fisher) in Binding Buffer C^94^ for 20 minute incubation at room temperature with rotation. The pre-cleared lysate was divided into two tubes, 10 µg of the biotinylated DNA probe was added to one tube, the other tube received no probe, and both were incubated at room temperature for 1.5 hours with rotation. 80 µl of washed Streptavidin Agarose beads were added to each tube with additional Binding Buffer C and incubated with rotation for 1 hour at room temperature. Beads were washed 4 times with cold PBS and resuspended in Laemmli buffer, boiled, and loaded on SDS-PAGE.

### Mouse experiments

Animal experiments were approved by the Institutional Animal Care and Use Committee (IACUC) of the Medical University of South Carolina (protocol numbers IACUC-2024-01814 and IACUC-2024-01706). The Division of Laboratory Animal Resources (DLAR) at the Medical University of South Carolina is fully accredited by AAALAC International. Mice used for biodistribution and therapy studies were NSG (NOD.Cg-Prkdc(scid) Il2rg(tm1Wjl)/SzJ; Jackson strain #005557) and biodistribution studies without tumors used B6 albino (B6(Cg)-Tyrc-2J/J; Jackson strain #000058). Mice were 6-8 weeks old at the start of each experiment. Mice were housed under specific pathogen-free conditions, 2-5 per cage, on a 12 h light/dark cycle, with chow and water available ad libitum. Animals were monitored 2-3x weekly for body weight, tumor measurements and clinical signs of GvHD in PBMC-engrafted cohorts. Retro-orbital and tail-vein injections and all imaging were performed under isoflurane anesthesia. Predefined humane endpoints were a tumor volume exceeding 20 mm in diameter, tumor ulceration, loss of >20% of initial body weight, body condition score below 2/5, or a moribund condition; animals reaching any endpoint were euthanized immediately. Euthanasia was by CO2 inhalation followed by cervical dislocation. Group sizes were kept to the minimum required to detect the effects of interest. All procedures were designed to minimize pain and distress.

### Subcutaneous tumors in mice

Mice were subcutaneously injected into the flank with 5E6 cancer cells in 1:1 solution of PBS and Matrigel Matrix (Catalog # CB-40234, Corning Life Sciences, Durham, NC). Tumor growth was monitored by caliper measurements twice per week. Caliper measurements were performed blind to group assignment.

### Humanization of mice

Healthy donor human PBMC were isolated from human peripheral blood Leukopak (Fresh, tenth, Cat # 200-0092) from STEMCELL Technologies (Vancouver, BC, Canada). Ficoll isolated PBMC were frozen in Recovery™ Cell Culture Freezing Medium (Catalog # 12648010, Gibco, Thermo Fisher, Waltham, MA) and stored in liquid nitrogen until use. On the day of injection, PBMC were thawed, washed, and resuspended in sterile PBS and the viability was checked. 1E7 PBMC per mouse were injected intraperitoneally on the same day as retro-orbital AAV injections of treatment. Mice were weighed twice per week and assessed for other signs of GvHD throughout experiments.

### AAV transduction in mice

AAV was diluted in sterile PBS on the day retro-orbital injection (at 1E11 or 1E12 vg/mouse). AAV was administered when subcutaneous tumors measured 400 mm^3^ for biodistribution studies and 100 mm^3^ for therapy studies. Mice were randomized based on tumor size before treatment.

### AAV

AAV preparations (AAV9 with Firefly Luciferase under the CMV promoter or 2b promoter) used in experiments shown in Figure 2 were purchased from the Viral Vector Core at the University of South Carolina, Columbia (Columbia, SC). The AAV preparations used in the remaining studies were purchased from VectorBuilder Inc. (Chicago, IL). Upon delivery on dry ice, AAV was stored directly at -80°C until use in an experiment.

### In vivo and ex vivo imaging

IVISbrite D-Luciferin Potassium was purchased lyophilized from Revvity Health Sciences, Inc (Waltham, MA) and resuspended as per manufacturer’s instructions in sterile PBS at 30 mg/mL, filtered through a 0.2 µm filter, and frozen in single use aliquots. On day of imaging, the substrate was thawed on ice protected from light and 100 ul of the solution was injected intraperitoneally. In vivo imaging was conducted weekly, and at the endpoint of the experiment, mice were euthanized and organs were resected for ex vivo imaging on a black paper background.

### Co-culture and in vitro cytotoxicity

Cancer cells were electroporated with plasmid DNA encoding BiTE/IL-15 under the CMV promoter at 10 ng/100,000 cells, stained with CellTrace Violet Cell Proliferation Kit (Cat. # C34557, Thermo Fisher), according to the kit protocol, and seeded into well plates. The following day, CD8+ T cells were isolated from healthy donor PBMC with the EasySep™ Human CD8+ T Cell Isolation Kit (STEMCELL Technologies, Canada). Isolated CD8+ T cells were resuspended in Immunocult with the conditions shown in **Supplemental Figure 5D** (supplementation with activation antibody mix (Activated CD8), hIL-15, PMA/Ion + hIL-15, or no supplementation). Recombinant IL-15 (NCI, 50388) was used at 10 ng/mL, anti-CD3/CD28 T cell activator antibody mix at 1:1000 (STEMCELL Technologies), and eBioscience™ Cell Stimulation Cocktail at 1:500 (00-4970-93, Thermo Fisher Scientific, Waltham, MA). The culture media was removed from the cancer cells and 200,000 T cells resuspended in the different supplemented media were added to each well. In the co-culture + BiTE/IL15 condition, T cells were resuspended only in Immunocult and the BiTE and hIL-15 were secreted by the cancer cells in the co-culture. T cells were harvested and assayed at 3- and 7-days post-co-culture. At day 7, remaining cancer cells were harvested with trypsin after removing T cells. Co-culture experiments were performed twice with PBMC from two different healthy donors.

### ELISA

To detect hIL-15 secreted from cells in culture media and in serum and tumor tissue extract from mouse experiments, the IL-15 Human SimpleStep ELISA® Kit (Cat # ab218266) from Abcam was used following kit protocols for sample preparation of cell culture supernatants, serum, and extracts from tissue homogenates. To detect secreted BiTE in media, an ELISA for PD-L1 scFv was performed. Recombinant human PD-L1 protein (active) was purchased from Abcam (ab280943; Waltham, MA) and reconstituted in PBS at a concentration of 100 µg/mL and stored in aliquots at -80°C. 96 well plates were coated with PD-L1 in PBS diluted to 1 µg/mL and serially diluted in the plate. Plate was incubated for 2 hours at room temperature, washed, and blocked with 5% BSA in PBS for 2 hours at room temperature. Conditioned media was added to the wells and incubated overnight at 4°C. The conditioned media was generated from cells electroporated with the BiTE/IL-15 DNA plasmid under the constitutive CMV promoter, harvested at 24 and 48h post-electroporation and stored at -80°C. After washing, anti-His tag antibody at 0.2 µg/mL was added and incubated for 2 hours at room temperature (THE His Tag Antibody Cat #: A00186, GenScript, Piscataway, NJ). Anti-mouse HRP-conjugated secondary antibody was used at a 1:10,000 dilution in blocking buffer and incubated for 2 hours at room temperature. Substrate was prepared right before use and absorbance (450nm) was read at 20 minutes (Cat #: 34006 and 34062, Thermo Fisher, Waltham, MA) on a SpectraMax iD5, Molecular Devices (San Jose, CA).

### Liver enzyme assay

Alanine Transaminase (ALT) activity in plasma and tumor lysate was measured using the ALT Activity Assay Kit (RayBiotech, GA) following the kit protocols.

### Lymphocyte isolation from tissues for flow cytometry

Tumors, lung, spleen were processed for lymphocyte isolation and stained for flow cytometry. Resected spleens were placed in cold FACS buffer (PBS + 2% FBS) and kept on ice until filtration through a 70 µm strainer. Red blood cells were removed with ACK lysing buffer (Catalog # A10492, Gibco, Waltham, MA). Tumors and lungs were resected, placed in chilled PBS, and kept on ice until dissociation. Tissues were dissociated into a single cell suspension with Miltenyi’s gentleMACS Dissociator according to the human tumor dissociation kit protocol, with the recommended enzyme R amount for TIL analysis (Miltenyi Biotec, Germany). The gentleMACS ptogram 37C_h_TDK_2 was used to dissociate tumor samples and 37C_m_lung to dissociate lung samples. Tissue slurry was strained through a 70 µm strainer, washed, and incubated with ACK lysing buffer. After washing, mononuclear cells were isolated with Lymphoprep density gradient medium (STEMCELL, Canada) according to the manufacturer’s protocol. The lymphocyte layer and the pellet containing tumor cells were collected for profiling via flow cytometry. Lymphocytes were resuspended in ImmunoCult™-XF T Cell Expansion Medium (STEMCELL Technologies, Canada) supplemented with human recombinant IL-2 (Catalog # 130-097-744, Miltenyi, Germany). Tumor cells were resuspended in RPMI + 10%FBS. A portion of the tumor cells were removed for IL-15 ELISA analysis. Cells were cultured overnight before staining and fixing. For the cytokine and intracellular markers, a portion of each lymphocyte sample was stimulated with eBioscience™ Cell Stimulation Cocktail at 1:500 (Catalog # 00-4970-93, Invitrogen, Waltham, MA) in the presence of BD GolgiStop™ Protein Transport Inhibitor at 1:1000 (Catalog # 554724, BD Biosciences, Franklin Lakes, NJ) for 4 hours before staining.

### FACS analysis

For all samples, cells were washed with PBS, stained with either BD Horizon™ Fixable Viability Stain (BD Biosciences, Franklin Lakes, NJ) or Helix NP™ NIR (BioLegend, San Diego, CA) according to manufacturer’s protocols, before washing with FACS Buffer (PBS + 2% FBS) and proceeding with antibody staining. Antibody staining was conducted in FACS Buffer for extracellular targets and then in conjunction with BD Cytofix/Cytoperm™ Fixation/Permeabilization Kit or eBioscience™ Foxp3/Transcription Factor Staining Buffer Set for intracellular targets. Antibody staining panels are listed in **Supplemental Table 3**. Samples were acquired on a Cytek Northern Lights™ spectral cytometer (Cytek Biosciences, Fremont, CA) and unmixed with the manufacturer’s software (SpectroFlo®). Analysis of isolated lymphocytes from mouse tissues was carried out on live/CD45+ population, and the gating strategy is shown in **Supplemental Figure 9.** Unmixed FCS files were analyzed programmatically with Python scripts (Python 3.11; NumPy 2.4.6, pandas 2.3.3, SciPy 1.17.1, Matplotlib 3.11.2 and openTSNE 1.0.4.), and the resulting gates were verified manually in FlowJo and FCS Express. Fluorescence intensities were transformed as arcsinh (x/6,000). Events were gated in the following order: removal of events saturating any scatter detector; a coarse scatter gate for debris (FSC-A > 2 × 10^5, SSC-A > 2 × 10^4); singlets (0.55 < FSC-H/FSC-A < 1.10); viability-dye-low events; human CD45+ events; and a lymphocyte scatter window. The viability and CD45 thresholds were placed independently for every sample by Otsu’s method rather than at a fixed value, because the per-sample viability threshold spanned 0.68–2.24 arcsinh units across the 72 samples; the lymphocyte scatter window was derived once per run as the 1st to 99th percentile of FSC-A and SSC-A of the CD4+ or CD8+ spleen cells of all twelve mice. CD3 was not used as a gating parameter at any step, because the anti-CD3 scFv of the BiTE blocks the epitope in treated animals, and PD-L1, the other target of the BiTE, was not used as a gating parameter for the same reason. T cells were defined without CD3 as CD4+ or CD8+ (CD4 T cells, CD4+CD8−; CD8 T cells, CD8+CD4−), with each marker thresholded per sample by Otsu’s method on the arcsinh scale. Two tumor samples were excluded because they contained no human CD45+; tumor n = 5 per group and lung and spleen n = 6 per group (**Supplemental Figure 9A**). Surface markers are reported as the percentage of the parent subset above that sample’s threshold for the marker, or as median fluorescence intensity where stated in the legend; granzyme B and Ki-67 are reported as median fluorescence intensity normalized to CD45 intensity in the same sample. Cytokine positivity was determined against the matched unstimulated aliquot of the same mouse: the threshold was the 99.5th percentile of that animal’s unstimulated CD4+/CD8+ distribution, and 0.5% was subtracted from the frequency measured in the stimulated aliquot. Unstimulated cytokine channels are unimodal. CD56+ frequencies in Figure 6A were read from the manually placed CD56 gate on the unstimulated cytokine aliquot rather than from an automated threshold, because CD56 forms a continuum rather than a bimodal distribution. One t-SNE was performed per antibody panel, on all treatment groups and tissues together. Up to 2,000 cells were drawn at random from each sample, each marker was scaled to its 0.1 to 99.9 percentile across the pooled cells, and the embedding was computed with openTSNE using perplexity 30, PCA initialization, the FFT-accelerated gradient approximation and a fixed random seed. The cytokine embedding used stimulated aliquots only; unstimulated aliquots were used for gating and for background subtraction. The two excluded tumor samples were removed before fitting, so the embeddings and the quantification cover the same 34 samples.

### RNA sequencing and analysis

Tissue samples for RNA extraction were stored immediately in RNAlater (AM7024, Thermo Fisher Scientific). RNA was extracted using the RNAeasy kit 150 bp paired end raw reads from Innomics were first quality checked using FastQC v0.12.1, with adapters and low-quality ends trimmed using Cutadapt v5.0^95^. Reads shorter than 20 bp were discarded. Trimmed reads were aligned to a concatenated human (GRCh38/hg38) and mouse (GRCm39/mm39) reference genome with a corresponding combined gene annotation file similar to the approaches outlined in Bradford (2016)^96^ and Callari (2018)^97^. The STAR (v2.7.10b) alignment settings were selected to eliminate reads that map to both human and mouse, specifically the --outFilterMultimapNmax parameter was set to one^98^. Read pairs were tallied with featureCounts for gene features using the -g to assign to each gene id^99^. Differential expression for human counts was determined using the DeSeq2 package^100^. Nonprotein coding genes and genes with counts ≥10 in fewer than six samples were excluded from the analysis. To account for potential unmodeled sources of variation, Surrogate Variable Analysis (SVA) was performed using the svaseq() function^101^. Significant surrogate variables (SVs) identified by SVA were incorporated into the DESeq2 design formula. Differentially expressed genes (DEGs) were designated based on an absolute |log_2_ fold change| > 0.5 and an adjusted p value < 0.05 using a two-tailed test of the Wald statistic and Benjamini-Hochberg adjustment. Volcano plots were created using ggplot2^102^. Gene Set Enrichment Analysis (GSEA) was performed using the clusterProfiler package in R^103^ and ranked gene lists ordered by the decreasing Wald statistic. Hallmark gene sets were obtained from the Molecular Signatures Database (MSigDB) collection H for *Homo sapiens*^104^. GSEA was performed separately for each treatment comparison using the GSEA() function, with a false discovery rate (FDR) threshold of 0.05. Results were visualized as dot plots and display the top enriched pathways.

### Precision cut tissue slices

Use of de-identified specimens is approved through the Hollings Cancer Center Tissue Biorepository at the Medical University of South Carolina (IRB Number: Pro00009235). Human tissue used in this study were from donors who consented to future research. Fresh tissue was processed within 1 hour of surgical resection. A 2.0% low melting point agarose was prepared in Hanks’ balanced salt solution and maintained at 42°C for at least 2 hr. Small pieces of tissue were inflated with the 2.0% agarose, solidified on ice, and sectioned at 350 μm thickness using vibrating blade microtome (Precisionary compresstome VF-300-0Z). The slices were cultured in DMEM/F-12 media supplemented with 10% FBS in 48-well plates. Slice viability was measured with the CellTiter-Blue Cell Viability Assay (Promega, Madison, WI). Reagent was added directly to the culture medium and the plates were returned to 37°C, 5% CO2 for 2 h, after which absorbance was read at 570 nm with 600 nm as the reference wavelength on a SpectraMax iD5, Molecular Devices (San Jose, CA). Wells without tissue, but containing medium and reagent, were used as blanks and were subtracted from every reading, and the same wells were read at each time point. AAV9/2b2b-GreenLantern and AAV9/CAG-GreenLantern (1E11 vg per well) were added and incubated at 37°C, 5% CO2 for 4-5 days before detecting fluorescence by plate reader. For immunofluorescence, tissue slices were washed in PBS 3 times (5 minutes each), fixed with 4% PFA for 25 minutes, permeabilized with 0.2% TX100 in PBS for 10 mins, and blocked with 0.2% BSA in PBS for 1 hour. All previous steps were carried out at room temperature on a gentle shaker, with samples protected from light. Primary antibody dilution for CK7 (anti-human CK7-AF594, clone W16155A, Catalog #601603, Biolegend) was prepared in 0.2% BSA in PBS at 1:250 and sample was incubated overnight at 4°C, protected from light. Primary antibody was washed off with 0.075% Tween-20 in PBS (3x 5 min), incubated with DAPI solution (1:1000) for 5 minutes at room temperature and mounted with Prolong Diamond Antifade mounting media and cured overnight at room temperature. Samples were imaged on the Andor BC43 benchtop confocal microscope in the MUSC Cell & Molecular Imaging Shared Resource. For the detection of IL-15, BiTE, TNFalpha, and GM-CSF expression, slices were homogenized in Qiagen RLT buffer. cDNA was generated using Bio-Rad iScript gDNA Clear cDNA Synthesis Kit and qPCR was conducted using Bio-Rad SsoAdvanced Universal SYBR Green Supermix. Primers are provided in **Supplemental Table 1**. Culture supernatant was collected from precision-cut tumor slices 5 days after transduction and shipped to Eve Technologies (Calgary, AB, Canada) on dry ice for assaying with the Human Cytokine Panel A 48-Plex Discovery Assay (HD48A). Concentrations below the lowest standard are reported as extrapolated values or as not detected, as indicated in Supplemental Figure 19.

### Statistical analysis

Statistical analysis of Figures 1–5 and Figure 8, and of Supplemental Figures 1–8 and 17, was performed in GraphPad Prism version 10 (GraphPad Software, Boston, MA). Unless otherwise stated in the figure legends, these data are expressed as mean (SD). Comparison between two groups was by Student’s t test, with Welch’s correction, and comparison between more than two groups by ordinary one-way ANOVA followed by Dunnett’s, Tukey’s or Holm-Šídák’s multiple comparisons test. p < 0.05 was considered statistically significant. The flow cytometry data in Figure 6 and Supplemental Figures 9–13 were analyzed in Python with SciPy 1.17.1. (n = 6 per group, n = 5 per group for tumor) and data are presented as medians with the 25th and 75th percentiles, with two-sided Mann-Whitney U test for comparisons. The comparisons in each panel form their own correction family and were adjusted with the Benjamini-Hochberg procedure (scipy.stats.false_discovery_control); q values quoted in Figure 6 are carried from the supplemental correction family that contains them and were not recomputed on the subset of markers shown in the main figure. Marker intensities displayed as t-SNE overlays are descriptive and were not tested.

## Data availability statement

All sequencing data are available through the Sequence Read Archive (SRA) PRJNA1570148. Processed data is available through the Gene Expression Omnibus repository (GSE357783). All code used is available at https://github.com/Wrangle-Lab/egottschalk_et_al_NKX2-1.

## Acknowledgements

This study was partially supported by the National Cancer Institute (NCI) grant R21CA288787 to JMW, the Department of War (DoW) Lung Cancer Research Program Idea Award HT94252410380 to JMW, MUSC Idea Development Award to JMW and MK, the Stone Award to JMW, and the Small Animal Imaging Unit, Flow Cytometry and Cell Sorting Shared Resource and the Biorepository & Tissue Analysis Shared Resource, and Cell & Molecular Imaging Shared Resource, at Hollings Cancer Center, Medical University of South Carolina (P30 CA138313). Illustrations in figures and figure layouts were prepared with BioRender.com and used under the Creative Commons Attribution (CC BY) 4.0 license.

## Author Contributions

JMW and EYG conceptualized and designed the study and acquired the funding support for the work leading to this publication. MK and AM provided critical methodological input and support in the early phase of the study. NQC provided tumor and lung biospecimens. EYG performed in vitro experiments. EYG, CW, SP, KD, ZM, IP, CM performed in vivo studies. AM designed flow cytometry antibody panels. EYG and CW analyzed data. SDG performed the sequencing analysis. CW and EYG performed experiments with precision-cut tissue slices. EYG wrote the manuscript. JMW, DT, SDG, NQC, and AM critically reviewed and edited the manuscript.

## Declaration of AI-assisted technologies in the manuscript preparation process

During the preparation of this work the authors used Claude Science (Anthropic; model claude-opus-5) to improve the readability and language of the manuscript and to assist with reference checking and formatting for submission. After using this tool/service, the authors reviewed and edited the content and take full responsibility for the content of the publication.

