## Supplemental Material for "Leveraging Lineage Addiction in Lung Adenocarcinoma with Oncogenic Transcription Factor-Responsive Gene Therapy"


***Supplemental Table 1:***
Primers sequences used.

| **Primers** | | |
| --- | --- | --- |
| **Target** | **Forward** | **Reverse** |
| hNKX2-1 | GGACACCATGAGGAACAGCG | CCATGAAGCGGGAGATGGC |
| hGAPDH | GGAGTCAACGGATTTGGTCGTA | GGCAACAATATCCACTTTACCAGAGT |
| Luc2 | GTG GTG TGC AGC GAG AAT AG | CGC TCG TTG TAG ATG TCG TTA G |
| mNKX2-1 | GGT TGG CGC CGT ACC AT | ACA TCC AAC AAG ATC GGC GT |
| hIL-15 | ATCTCCATCCAGTGCTACCT | CTTCAGGTCGGAGATCACATTC |
| BiTE | ACCCTGACAATCTCCTCTCT | CCCTCTTGATCTCCACCTTTG |

***Supplemental Table 2:***
Electroporation settings used for each cell line. Settings were optimized for each cell line using GFP DNA plasmid and Neon optimization protocol, and flow cytometry to detect GFP expression and cell death.

| **Electroporation settings** | | | |
| --- | ---: | ---: | ---: |
| **Cell line** | **Voltage** | **Pulse width** | **Pulse number** |
| A549 | 1200 | 30 | 2 |
| H441 | 1700 | 20 | 1 |
| BEAS-2B | 1,290 | 20 | 2 |
| H1703 | 1550 | 10 | 3 |
| H838 | 1300 | 20 | 2 |
| H1155 | 1100 | 40 | 1 |
| H2087 | 1500 | 20 | 2 |
| H358 | 1600 | 10 | 3 |
| H2935 | 1400 | 20 | 2 |

***Supplemental Table 3:***
Antibodies used for Western blotting, flow cytometry panels, immunofluorescence.

| **Target** | **Color** | **Company** | **Catalog #** | **Clone** |
| --- | --- | --- | --- | --- |
| CD45 | BV510 | BioLegend | 304035 | H130 |
| CD3 | BV711 | BioLegend | 344838 | SK7 |
| CD4 | APC-Cy7 | BioLegend | 317418 | OKT4 |
| CD8 | PerCP-Cy5.5 | BioLegend | 301032 | RPA-T8 |
| CD56 | PE | eBioscience | 12-0567-42 | CMSSB |
| CD16 | FITC | BD Horizon | 555406 | - |

| | | | | |
| --- | --- | --- | --- | --- |
| CD38 | APC | BioLegend | 356605 | HB-7 |
| CD69 | AF700 | BioLegend | 310922 | FN50 |
| CD26 | BV650 | BD Horizon | 744451 | M-A261 |
| CD28 | BV480 | eBioscience | 414-0289-41 | CD28.2 |
| ICOS | PeVio770 | MACS Miltenyi | 130-127-987 | REA192 |
| CD122 | BV421 | BD Horizon | 562887 | Mik-ß3 |
| CTLA4 | BV605 | BioLegend | 369610 | BNI3 |
| PD1 | BV786 | BD Horizon | 563789 | EH12.1 |
| EpCam | PE | BioLegend | 324206 | 9C4 |
| His-tag | FITC | BioLegend | 362618 | J095G46 |
| PD-L1 | BV650 | BD Horizon | 563740 | MH1 |
| live/dead | Fix viability 620 | BD Horizon | 564996 | |
| Cytokeratin 7 | AF594 | BioLegend | 601603 | W16155A |
| NKX2.1/TTF1 | - | Seven Hills Bioreagents | Wrab1231 | |
| Rabbit IgG | AF594 | Invitrogen | A21207 | |
| B-Actin | - | Sigma Aldrich | A5441 | |

***Supplemental table 4***

Calculation: (Tumor Luc2 relative mRNA/Tumor DNA copy#)/(Liver Luc2 relative mRNA/Liver DNA copy#)

**1E11 AAV9/2b-Luc2 2b promoter selectivity**

| | |
| --- | --- |
| Lung/Liver Selectivity | 10.0 |
| Kidney/Liver Selectivity | 0.2 |
| Thyroid/Liver Selectivity | 0.1 |
| Hypothalamus/Liver Selectivity | 0.3 |
| **Tumor/Liver Selectivity** | **264.6** |

**1E12 AAV9/2b-Luc2 2b promoter selectivity**

| | |
| --- | --- |
| Lung/Liver Selectivity | 17.1 |
| Kidney/Liver Selectivity | 0.4 |
| Thyroid/Liver Selectivity | 1.4 |
| Hypothalamus/Liver Selectivity | 1.0 |
| **Tumor/Liver Selectivity** | **125.3** |

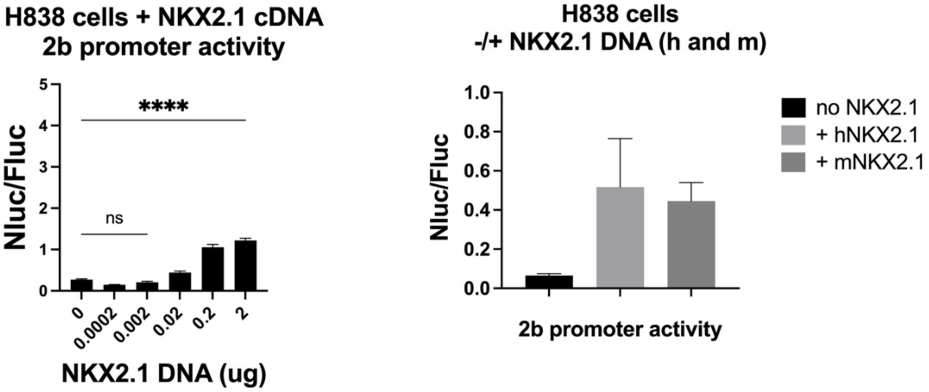


***Supplemental Figure 1:*** **NKX2-1-dependent activity of experimental promoter (2b) in H838 NKX2-1-low cells.** Dual luciferase reporter assays in the NKX2.1-low NSCLC line H838, co-electroporated with the Nanoluciferase reporter under the 2b promoter and the Firefly luciferase reporter under the constitutive PGK promoter. Activity is expressed as Nluc normalized to Fluc. Mean and SD shown, $n=5$ wells per condition in both panels. A) Titration of human NKX2.1 cDNA from 0 to 2 µg per 1E6 cells. Ordinary one-way ANOVA, $F(5,24)=660.3$, $p<0.0001$, with Dunnett’s multiple comparisons test against the 0 µg control: 0.0002 µg fell below the control, $p=0.0003$; 0.002 µg was not significantly different, $p=0.062$, marked ns; and 0.02, 0.2 and 2 µg were all above the control, $p=0.000003$, $p<0.000001$ and $p<0.000001$ respectively, with 0 versus 2 µg marked ****. B) Activity of the 2b promoter in H838 cells without NKX2.1 cDNA (black) or with human (light grey) or mouse (dark grey) NKX2.1 cDNA, showing that both orthologs activate the promoter.

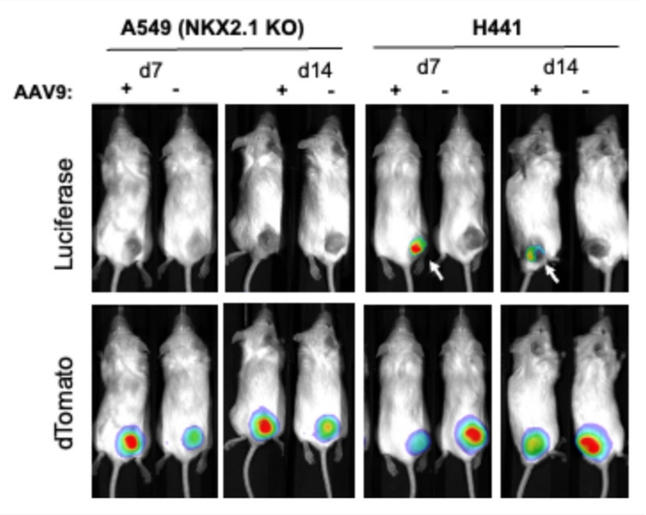


***Supplemental Figure 2:*** **Time course of reporter expression from the 2b promoter in subcutaneous tumors.** Female NSG mice bearing subcutaneous A549 *NKX2-1* KO (left) or H441 (right) tumors, both stably expressing dTomato, were injected intravenously (tail vein) with 1E12 vg/mouse of AAV9-2b-luciferase (AAV9 +) or left untreated (AAV9 –) and imaged at day 7 and day 14 post-injection. Top row, luciferase signal; bottom row, dTomato signal identifying the tumor. White arrows indicate luciferase signal at the H441 tumor, which is present at both time points and absent from the A549 *NKX2-1* KO tumors and from all untreated mice. $n=1$ mouse per condition; quantification of the same pilot, including day 4, is shown in Figure 3C.

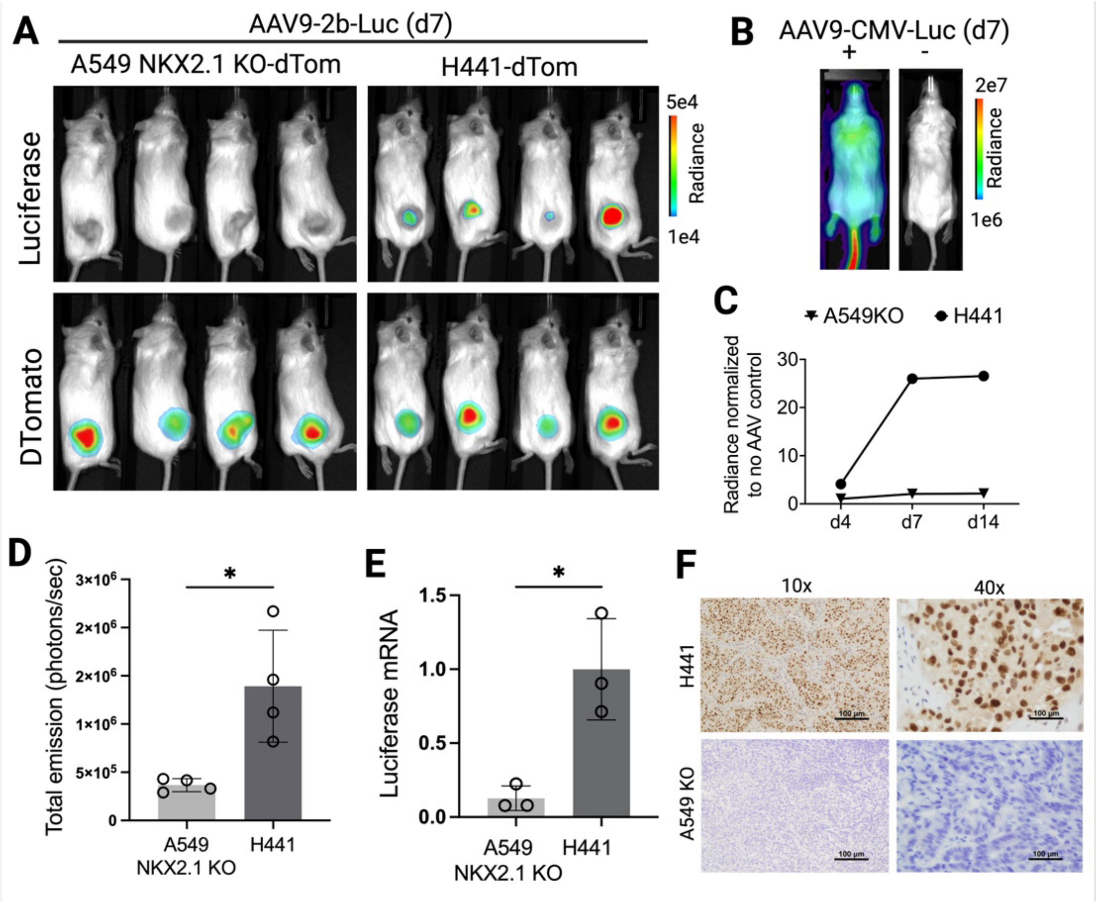


***Supplemental Figure 3:*** **NKX2-1-specific promoter functions in vivo in NKX2-1-dependent manner.** 3A: Female NSG mice (n=4) bearing subcutaneous xenograft tumors of human NSCLC cell lines (A549 *NKX2-1* KO on left and H441 on right). Both cell lines were engineered to stably express the dTomato fluorescent reporter, shown in bottom row. Mice were injected intravenously (via tail-vein) with $10^{12}$ vg/mouse of AAV9-luciferase under the control of the experimental promoter (2b) and imaged at 7 days post injection (top row). 3B: Female NSG mice received $10^{12}$ vg/mouse of AAV9-luciferase under the control of the CMV promoter, left, or no AAV, right), and were imaged 7 days later. 3C: Luciferase signal (normalized to no AAV control mice (background levels)) in tumor-bearing mice (n=1) at day 4, 7, and 14 after AAV9-2b-luciferase tail vein injection. A549 *NKX2-1* KO (triangle) and H441 (circle). Data represent a single mouse for each condition. 3D: Luciferase signal (total emission (photons/sec)) of the tumors shown in 2A at day 7. A549 *NKX2-1* KO tumors (light grey) and H441 tumors (dark grey). Data represent the mean (SD) (n=4) (Unpaired t test with Welch’s correction, two-tailed; *p=0.0377). 3E: Luciferase mRNA levels from qPCR in the tumors shown in 2A, collected on day 7 post-AAV injection. A549 *NKX2-1* KO tumors (light grey) and H441 tumors (dark grey). Data represent the mean (SD) (n=3) (Unpaired t test, two-tailed; *p=0.0128). 3F: Subcutaneous flank tumors from NSG mice were removed and processed for FFPE, stained with anti-NKX2-1 antibody, and counterstained with H&E. H441 tumor is shown in the top row and A549 *NKX2-1* KO tumor is shown in the bottom row. 10x magnification is shown on the left and 40x magnification on the right.

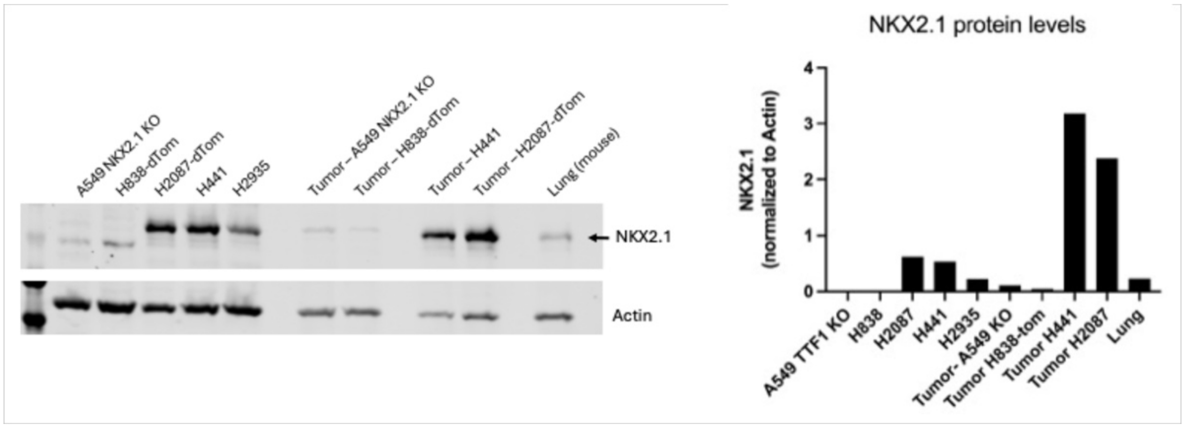


***Supplemental Figure 4:*** **NKX2-1 protein levels in NSCLC cell lines and in subcutaneous tumors.** A) Western blot of whole-cell lysates probed with anti-NKX2-1 (upper panel) and anti-Actin (lower panel). Lanes 1–5, cultured cell lines (A549 *NKX2-1* KO, H838-dTomato, H2087-dTomato, H441, H2935); lanes 6–9, lysates from subcutaneous xenograft tumors of the same lines (A549 *NKX2-1* KO, H838-dTomato, H441, H2087-dTomato); lane 10, normal mouse lung. B) Quantification of the blot in A), NKX2-1 band intensity normalized to Actin in the same lane, in the same order.

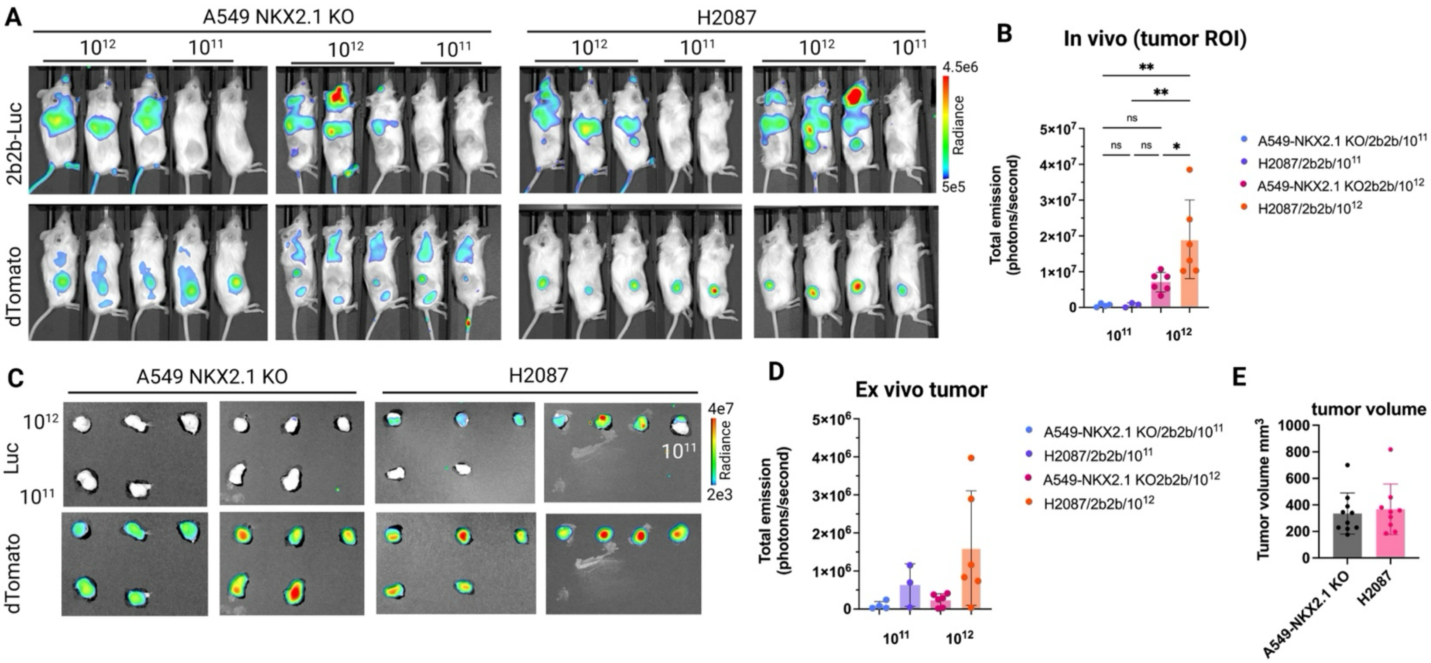


***Supplemental Figure 5:*** **The 2b2b promoter drives reporter expression in a second NKX2-1-high tumor model.** NSG mice bearing subcutaneous A549 *NKX2-1* KO or H2087 tumors, both stably expressing dTomato, received AAV9-Luc2 under the 2b2b promoter retro-orbitally at 1E11 or 1E12 vg/mouse and were imaged at day 7. A) In vivo imaging; top row, luciferase; bottom row, dTomato. B) Quantification of the in vivo luciferase signal in the tumor region of interest (total emission, photons/sec). n=4 (A549 *NKX2-1* KO, 1E11), 6 (A549 *NKX2-1* KO, 1E12), 3 (H2087, 1E11) and 6 (H2087, 1E12) mice. Ordinary one-way ANOVA ($p=0.0014$) with Tukey’s multiple comparisons test across all six pairwise comparisons, $\alpha=0.05$, adjusted p values reported: H2087/2b2b/1E12 versus A549 *NKX2-1* KO/2b2b/1E11 **$p=0.0027$, versus H2087/2b2b/1E11 **$p=0.0060$, and versus A549 *NKX2-1* KO/2b2b/1E12 *$p=0.0285$; the three remaining comparisons were not significant (adjusted $p\geq0.44$). C) Ex vivo imaging of the excised tumors from the mice in A); top row, luciferase; bottom row, dTomato. D) Total emission for the ex vivo tumor images in C), same animals and group sizes as B). Ordinary one-way ANOVA ($F(3,15)=3.190$, $p=0.0543$) with Tukey’s multiple comparisons test; no pairwise comparison reached significance. E) Tumor volume (mm3) at the time of imaging, A549 *NKX2-1* KO (n=10) and H2087 (n=9). Luc2 signal was highest in H2087 tumors at the 1E12 dose and was at or near background in A549 *NKX2-1* KO tumors at both doses, with comparable tumor volumes between models. Bars represent the mean (SD).

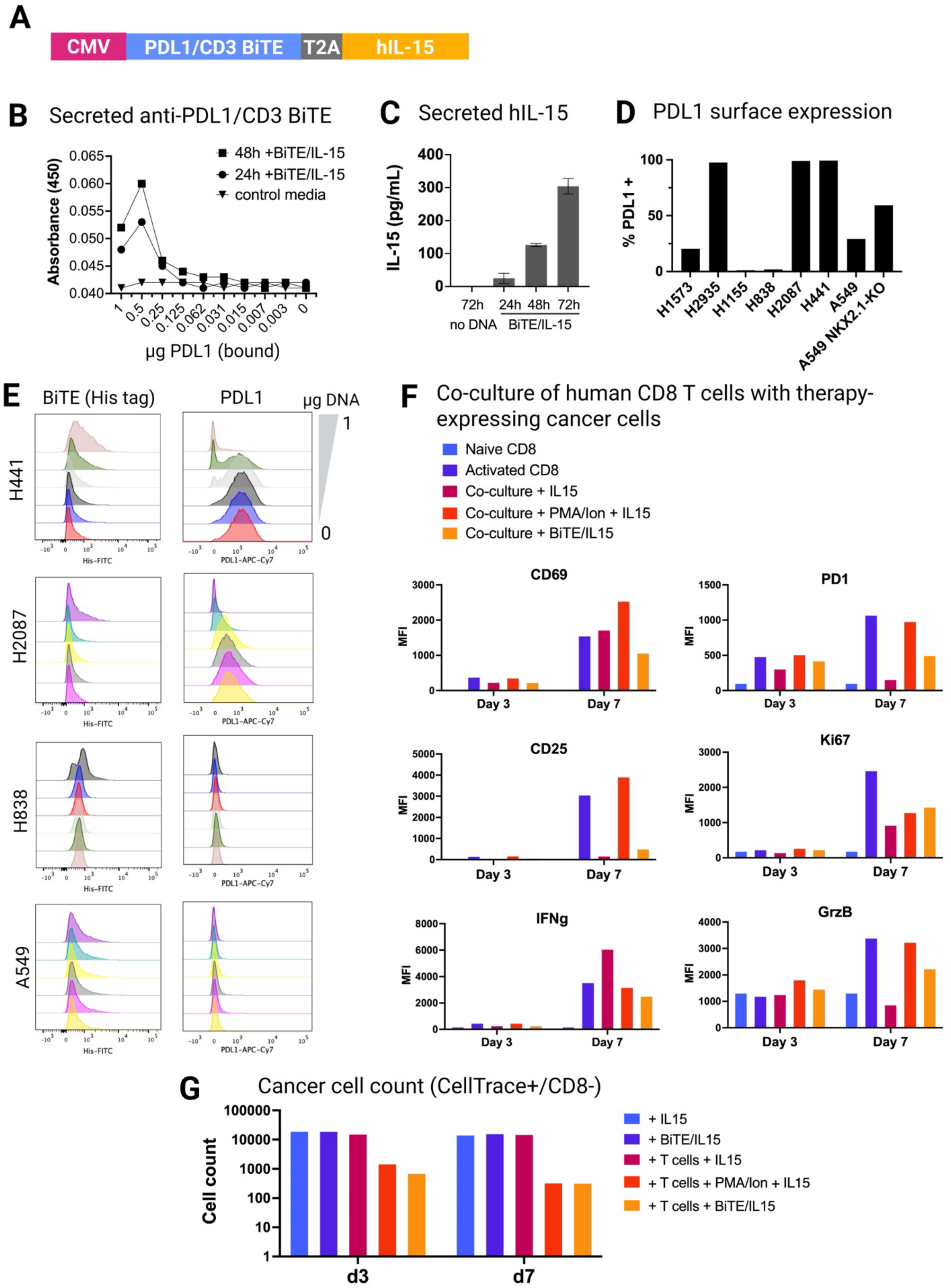



***Supplemental Figure 6:*** **Anti-PD-L1xCD3 BiTE and IL-15 secreted by lung cancer cell lines induces T cell activation and cancer cell killing in co-culture.** A) Schematic of therapy bicistronic construct of PD-L1/CD3 BiTE and hIL-15 separated by T2A under CMV promoter. B-C) A549 cells were electroporated with a DNA plasmid encoding the therapy (1ug DNA/1E6 cells) or mock electroporated. ELISA on culture media to detect secreted anti-PD-L1 BiTE on PD-L1 coated wells (B) or hIL-15 (C). D) Flow cytometry for PD-L1 surface expression on NSCLC cancer cell lines. E) NSCLC cells electroporated with plasmid DNA encoding BiTE/IL-15 ranging from 1ug/1E6 cells to 0ug. At 48h cells were stained for surface His tag (the BiTE has a His tag) and surface PD-L1 and analyzed by flow cytometry. F) CD8+ T cells isolated from healthy human PBMC were co-cultured with BiTE/IL-15 expressing A549 cells for 7 days. Cells were analyzed by flow cytometry at d3 and d7 for indicated markers of activation, cytotoxicity, and proliferation and compared to naïve CD8+ T cells (blue bars), CD8+T cells activated with PMA/Ionomycin (orange), in co-culture with A549 cells and recombinant hIL-15 (pink) and electroporated A549 cells expressing BiTE/hIL-15 (yellow). G) Co-culture as described in F), but A549 cells were labeled with CellTrace Violet before seeding. All cells were harvested for flow cytometry and CellTrace +/CD8- cells were counted as a measure of cancer cell killing.

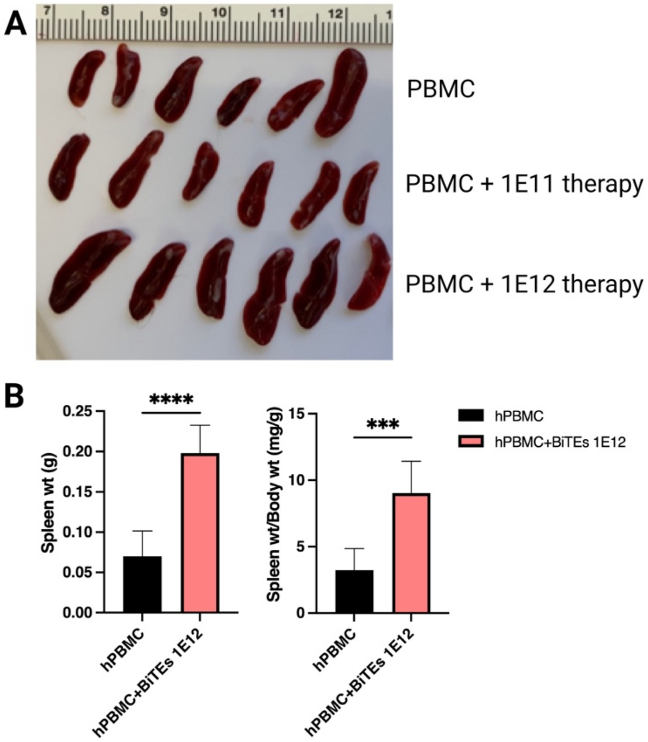



***Supplemental Figure 7*: Spleen size and weight in treated and control humanized mice.** A) Spleens resected at endpoint (day 29 post-therapy) from NSG mice bearing H441 tumors that received human PBMC alone (top row), hPBMC + AAV9-2b2b-BiTE/IL-15 at 1E11 vg/mouse (middle row; resected at d28 and stored in PBS), or hPBMC + AAV9-2b2b-BiTE/IL-15 at 1E12 vg/mouse (bottom row); ruler scale in cm. B) Spleen weight (g, left) and spleen weight normalized to body weight (mg/g, right) at the same endpoint, for the hPBMC-only and 1E12 groups; the 1E11 cohort is shown in the photograph only and was not weighed. Bars are the mean and whiskers the standard deviation, n=6 mice per group. Spleen weight: unpaired two-tailed t test, $t=6.689$, $df=10$, ****$p<0.0001$. Spleen weight relative to body weight: unpaired two-tailed t test, $t=4.907$, $df=10$, ***$p=0.0006$.

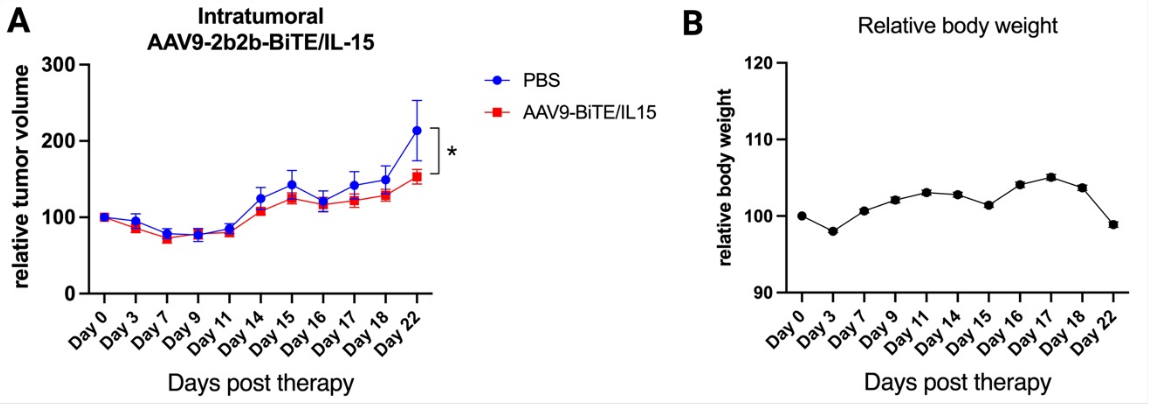


***Supplemental Figure 8:*** **A single intratumoral dose of AAV9-2b2b-BiTE/IL-15 delays tumor growth.** NSG mice bearing subcutaneous H441 tumors received human PBMC and a single intratumoral injection of AAV9 carrying BiTE/IL-15 under the 2b2b promoter, or PBS. A) Tumor volume relative to the volume at treatment (day 0). PBS, blue circles; AAV9-BiTE/IL-15, red squares. Points are group means (SD); n=8 mice per group from day 0 to day 18, and n=7 (PBS) and n=6 (AAV9-BiTE/IL-15) at day 22. Paired two-tailed t test on the group means across the eleven time points: mean difference −14.4 (95% CI −25.9 to −2.8), $t=2.774$, $df=10$, *$p=0.0196$. B) Body weight relative to day 0 over the same period; points are means (SD), n=8 (n=7 at day 22).

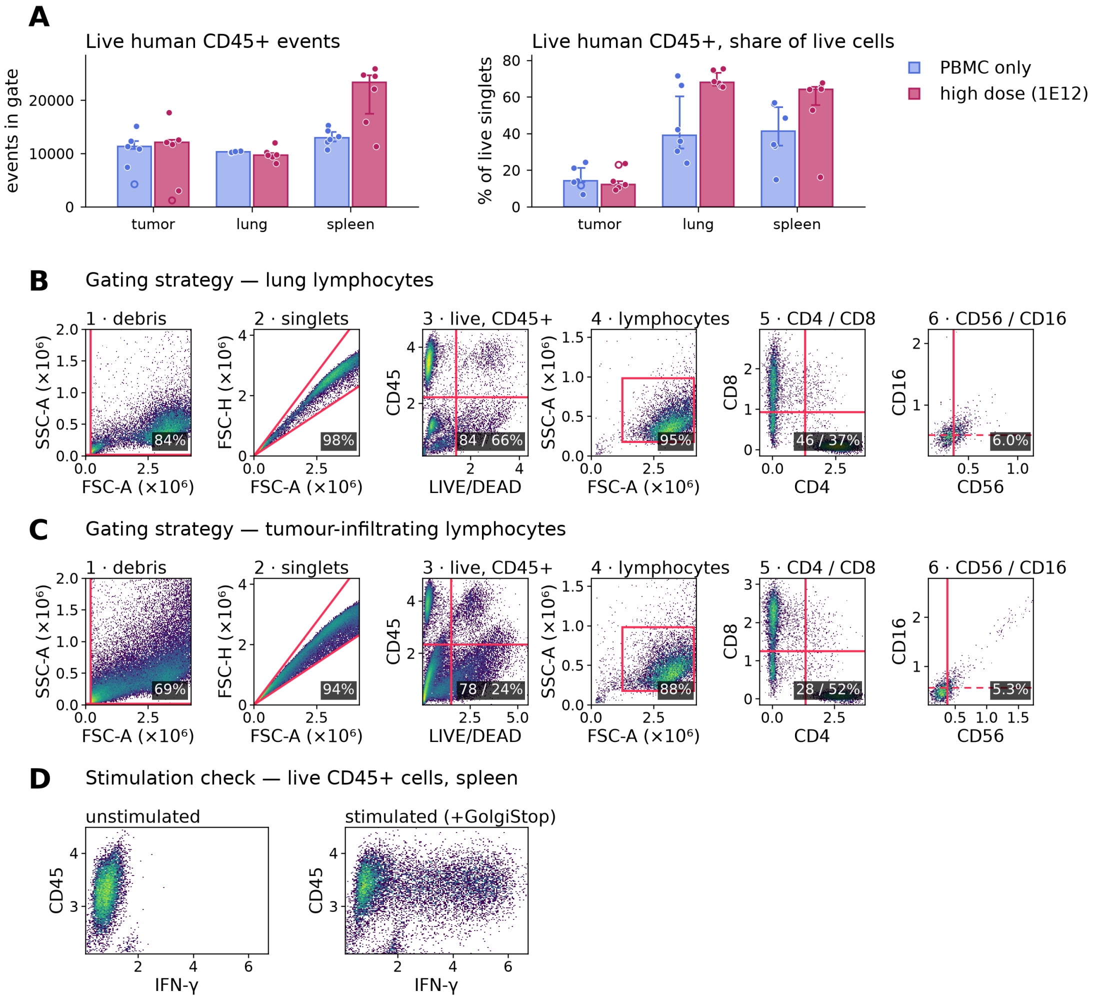


***Supplemental Figure 9:*** **Human CD45+ recovery and the gating applied for Figure 6.** A) Live human CD45+ recovery from each sample, PBMC-only and high-dose (1E12 vg AAV9) groups: absolute events in the gate (left) and the same cells as a percentage of live singlets (right). Bars are group medians and whiskers the interquartile range (25th to 75th percentile); points are individual mice. Open circles mark the two tumor samples whose CD45 gate resolved no positive population, which are plotted but excluded from the medians and from every analysis in Figure 6. B–D) Gating strategy used for Figure 6, on a representative control animal. B) Lung and C) tumor-infiltrating lymphocytes. D) Stimulation check on live CD45+ spleen cells, unstimulated against stimulated with GolgiStop. Fluorescence axes are arcsinh-transformed (cofactor 6,000); scatter axes are in raw units. Red lines are the gates applied. Every fluorescence threshold is placed independently for each sample by Otsu's method, so gates track between-sample movement of each population. The lymphocyte scatter window is the one fixed gate, derived once per run as the 1st to 99th percentile of FSC-A and SSC-A of the CD4+ or CD8+ spleen cells of all twelve mice. CD3 is not used as a gating parameter, because the anti-CD3 scFv of the BiTE occludes the epitope in treated animals. Percentages are of the preceding gate; in step 3 the pair is live (of singlets) and human CD45+ (of live), in step 5 the two values are CD4+CD8− and CD8+CD4− as a percentage of the lymphocyte window, and in step 6 the value is CD56+ as a percentage of that same window. The dashed line in step 6 is the CD16 threshold, shown for reference.

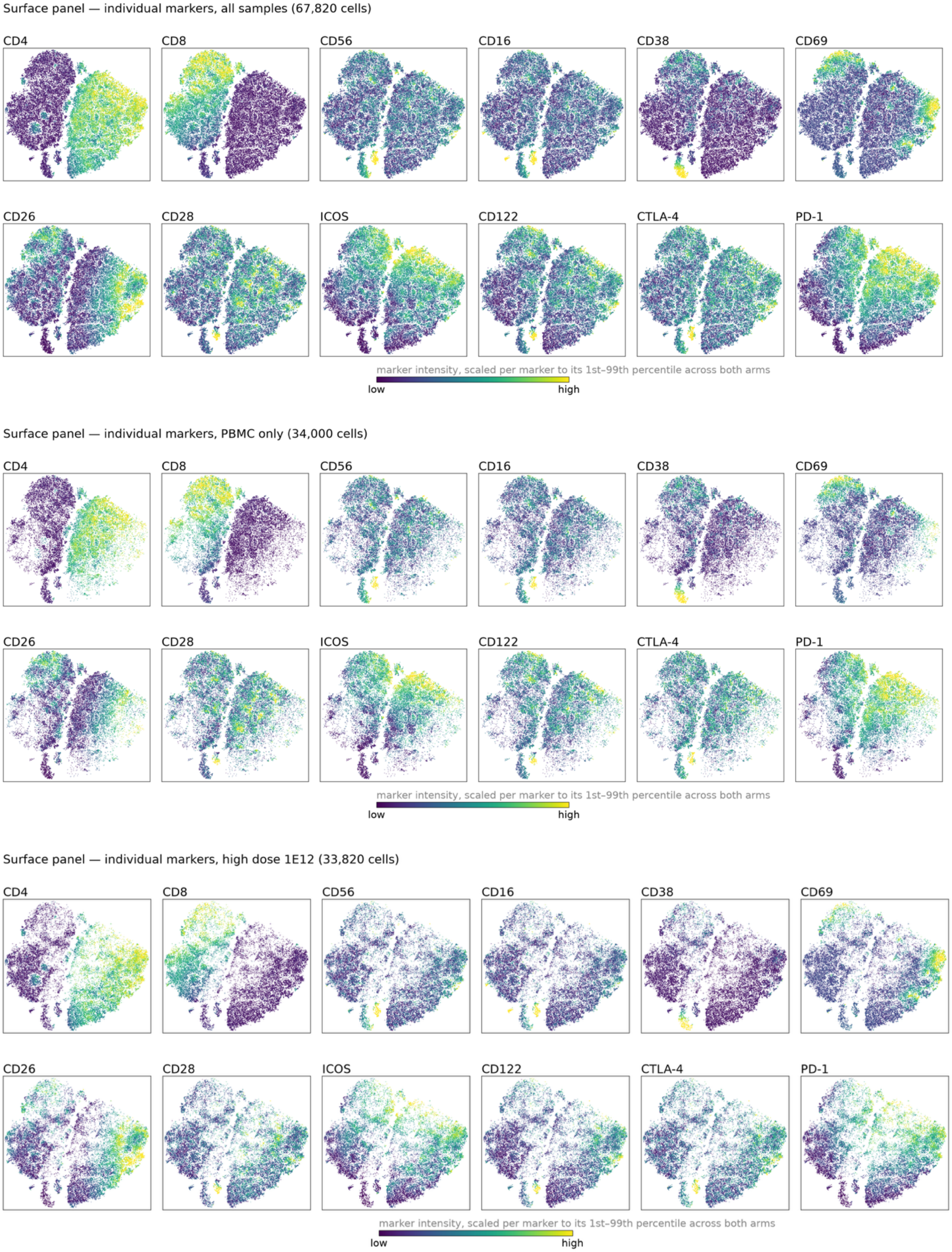


***Supplemental Figure 10:*** **Complete surface-marker set on the t-SNE projection of Figure 6B and 6D.** The embedding is the one shown in Figure 6B, fitted once on live human CD45+ lymphocytes from both treatment groups and all three tissues (67,820 cells; 34,000 PBMC-only and 33,820 high dose), with CD45 and CD3 excluded from the embedding. Each map is colored by the intensity of a single marker, scaled to that marker's 1st–99th percentile across all plotted cells: CD4, CD8, CD56, CD16, CD38, CD69, CD26, CD28, ICOS, CD122, CTLA-4 and PD-1. Top block, all samples; middle block,

PBMC-only samples (34,000 cells); bottom block, high-dose (1E12) samples (33,820 cells). The same color scaling is used in all three blocks, so intensity is directly comparable between treatment groups.

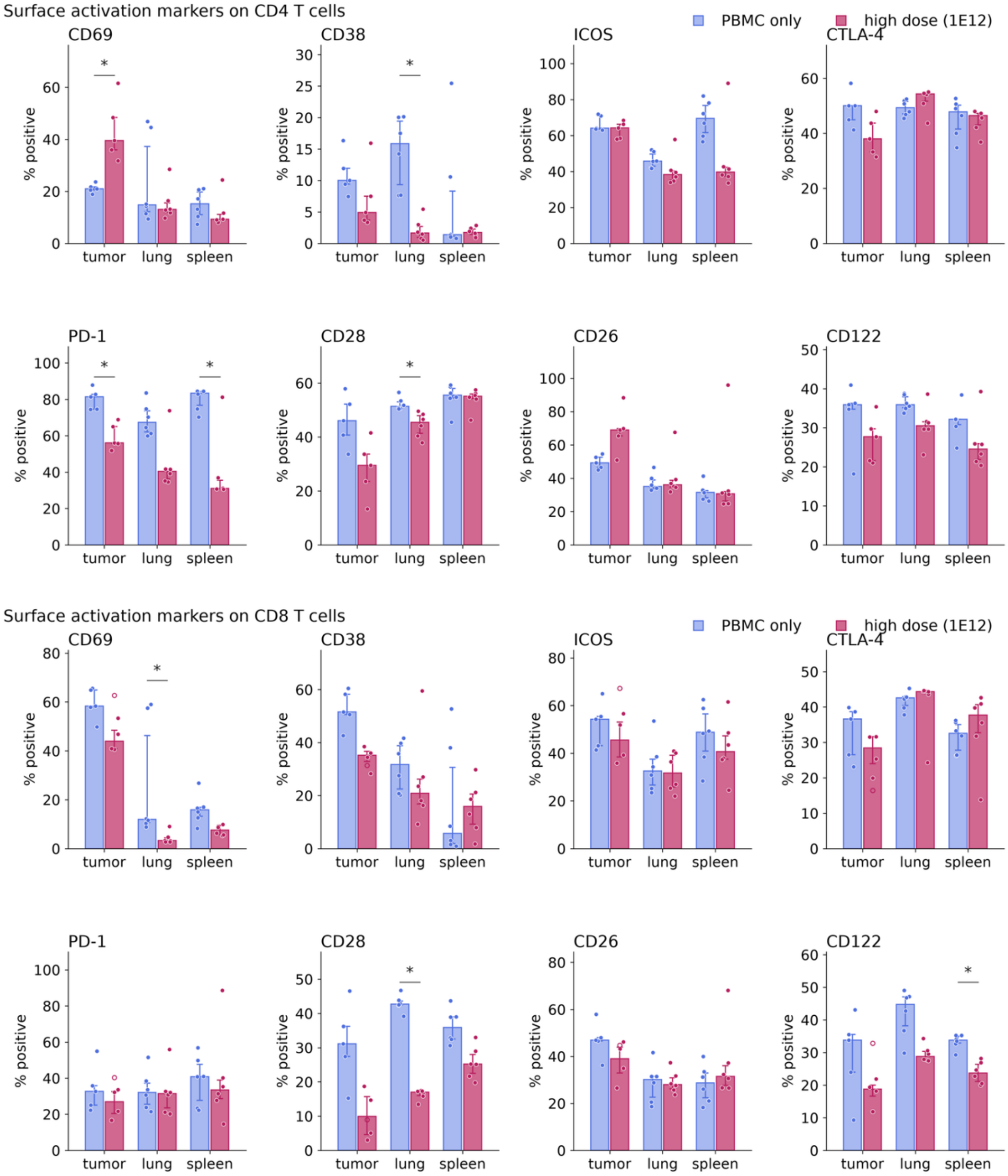


***Supplemental Figure 11:*** **Surface activation markers on CD4 and CD8 T cells in tumor, lung and spleen.** CD4 T cells, top figure and CD8 T cells, bottom figure, from mice given human PBMC alone (blue) or human PBMC + AAV9-2b2b-BiTE/IL-15 at 1E12 vg/mouse (magenta). Each marker is the percentage of the subset above a threshold set independently for every sample by Otsu's method on all gated lymphocytes of that sample. Bars are group medians and whiskers the interquartile range; points are individual mice, and open circles mark samples with fewer than 100 events in the subset gate, which are plotted but excluded from the medians and from the tests. n = 6 versus 6 for lung and spleen and 5 versus 5 for tumor, except CD8 T cells in tumor (5 versus 4); the two tumor samples whose CD45 gate did not resolve (Supplemental Figure 9A) are excluded throughout. Two-sided Mann-Whitney tests on per-mouse values with Benjamini-Hochberg correction applied across the 24 comparisons in each figure; *$q < 0.05$. Unmarked comparisons are not significant after correction. The markers shown in Figure 6F–I and 6L–M are a subset of these, and the q-values quoted there are carried from this correction family.

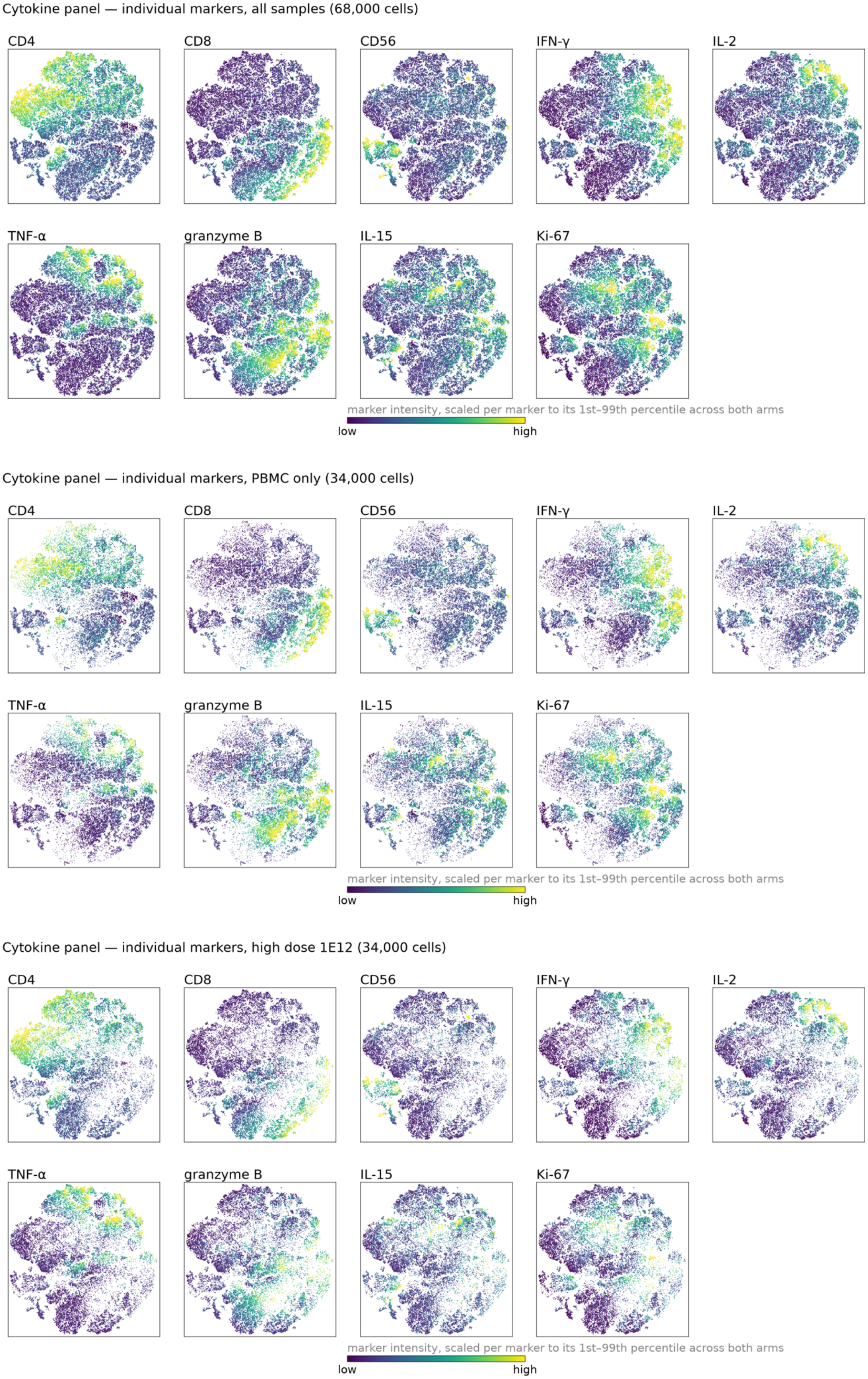


***Supplemental Figure 12:*** **Complete cytokine-panel marker set on the t-SNE projection of Figure 6C and 6E.** The embedding is the one shown in Figure 6C, fitted once on live human CD45+ lymphocytes from the stimulated aliquots of both treatment groups and all three tissues (68,000 cells; 34,000 PBMC-only and 34,000 high dose), with CD45 and CD3 excluded from the embedding. Each map is colored by the intensity of a single marker, scaled to that marker's 1st–99th percentile across all plotted cells: CD4, CD8, CD56, IFN-γ, IL-2, TNF-α, granzyme B, IL-15 and Ki-67. Top block, all samples; middle block, PBMC-only samples; bottom block, high-dose (1E12) samples. The same color scaling is used in all three blocks, so intensity is directly comparable between treatment groups.

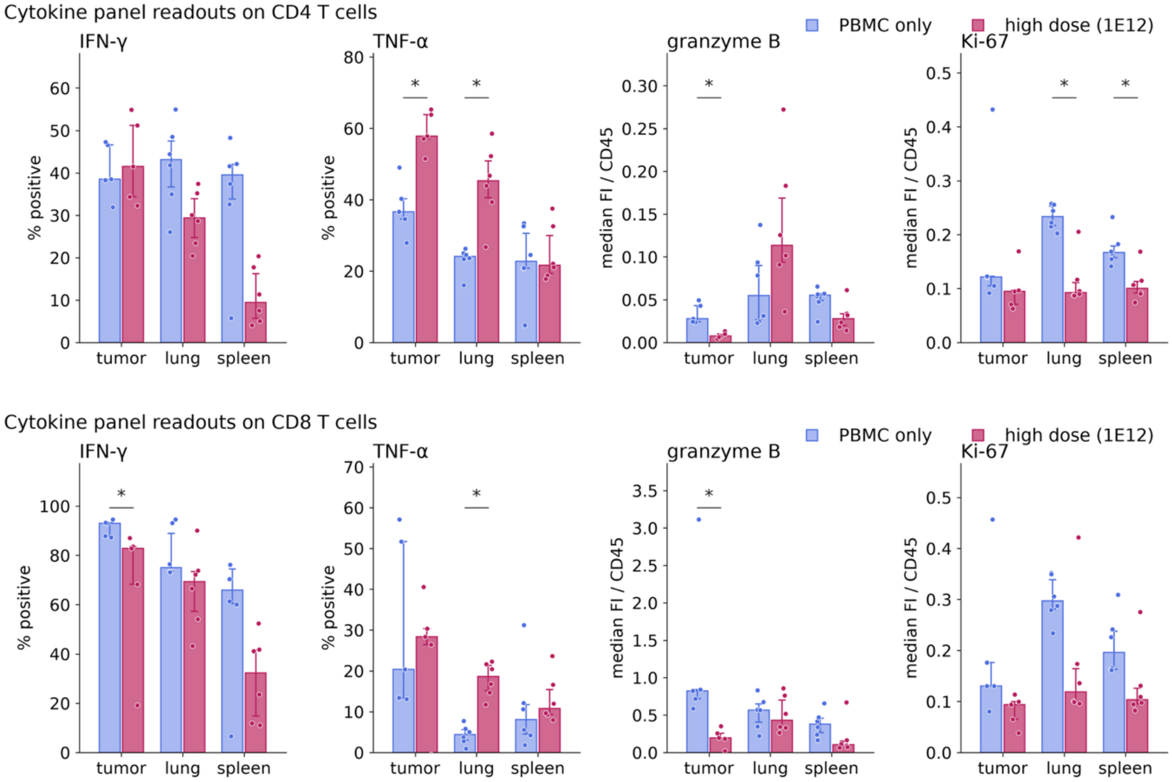


***Supplemental Figure 13:*** **Cytokine and proliferation readouts on CD4 and CD8 T cells in tumor, lung and spleen.** IFN-γ, TNF-α, granzyme B and Ki-67 on CD4 T cells, top figure, and CD8 T cells, bottom figure, from mice given human PBMC alone (blue) or human PBMC + AAV9-2b2b-BiTE/IL-15 at 1E12 vg/mouse (magenta). IFN-γ and TNF-α are stimulation-induced and are shown as the percentage positive after subtraction of each mouse's own unstimulated aliquot (99.5th percentile of the matched distribution). Granzyme B and Ki-67 are constitutive and are shown as ex vivo content, median fluorescence intensity normalized to CD45 median fluorescence intensity on all gated lymphocytes in the same tube. Bars are group medians and whiskers the interquartile range; points are individual mice, and open circles mark samples with fewer than 100 events in the subset gate, which are plotted but excluded from the medians and from the tests. $n = 6$ versus 6 for lung and spleen and 5 versus 5 for tumor. Two-sided Mann-Whitney tests on per-mouse values with Benjamini-Hochberg correction applied across the 12 comparisons in each figure; *$q < 0.05$. Unmarked comparisons are not significant after correction. The markers shown in Figure 6F–G and 6J–K are a subset of these, and the q-values quoted there are carried from this correction family.

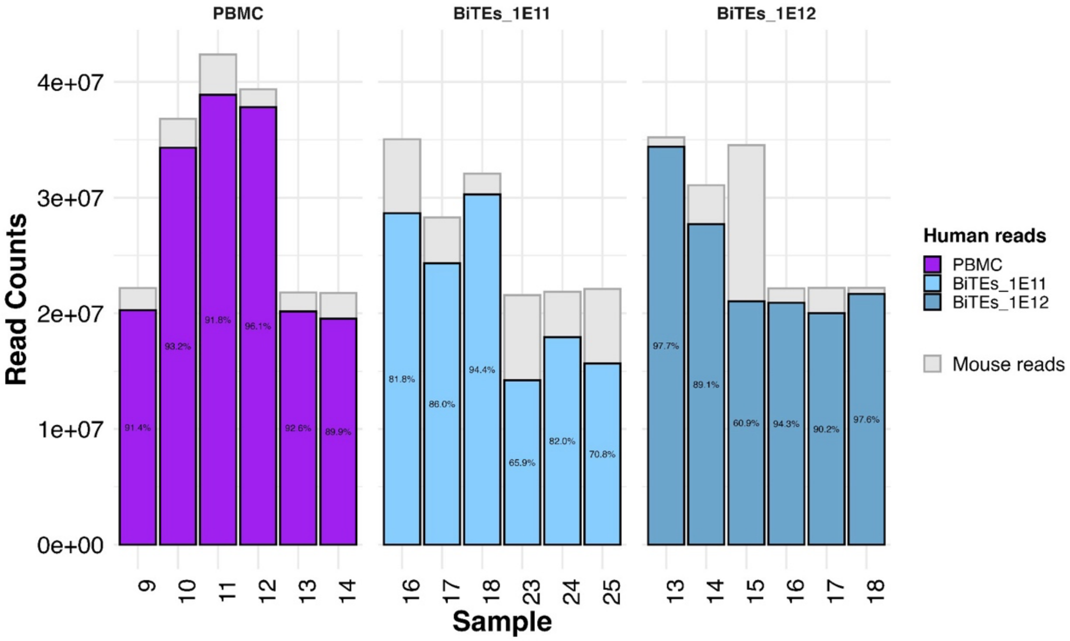


***Supplemental Figure 14:* Gene assigned read counts attributed to human (purple and blues) or mouse (gray) based on alignment to a concatenated human-mouse genome using reference genomes hg38 (human) and mm39 (mouse).**

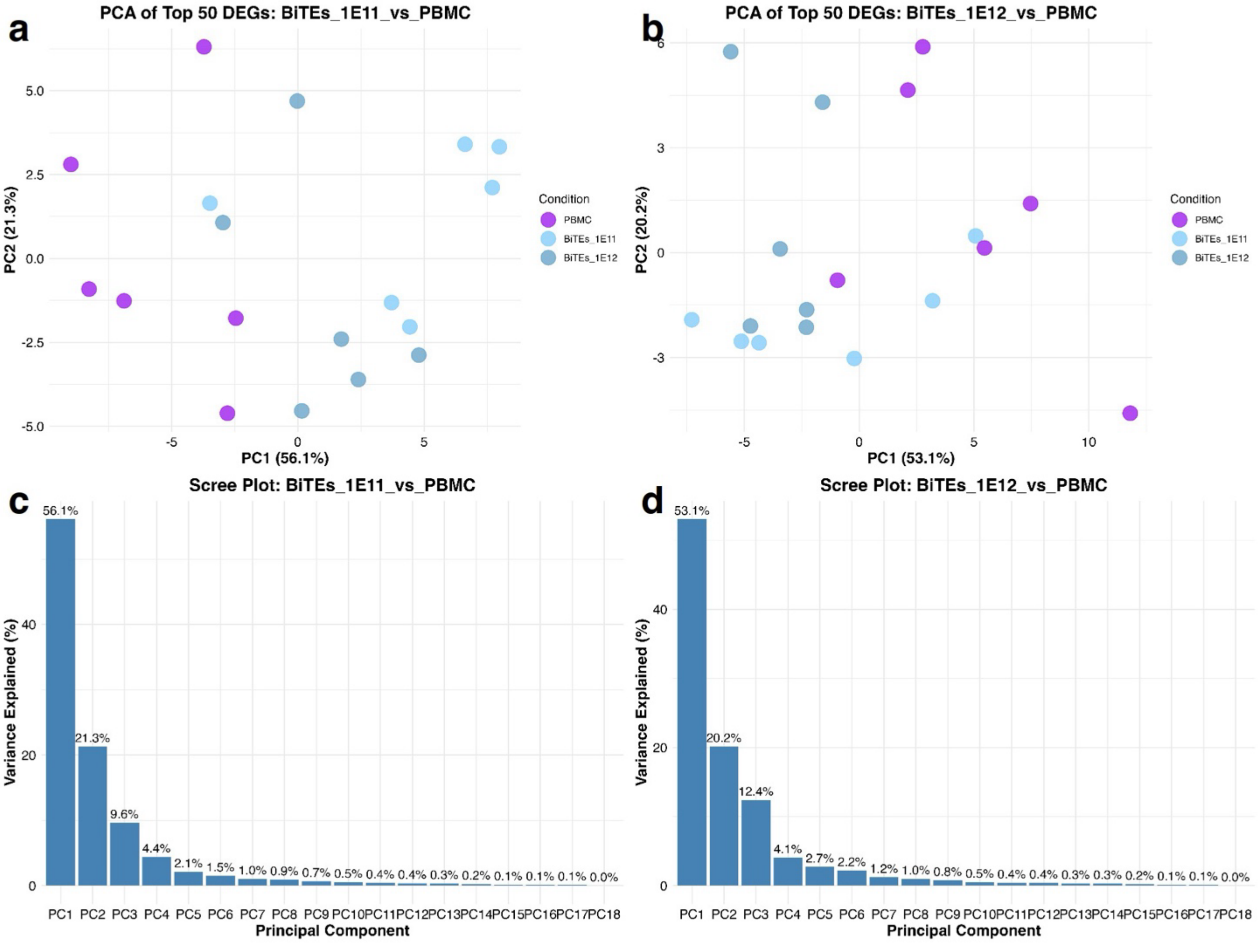


***Supplemental Figure* 15:** A) PCA plot of gene counts of all samples limited to the top 50 DEGs in the BiTEs 1E11 vs PBMC comparison. B**)** PCA plot of gene counts of all samples limited to the top 50 DEGs in the BiTEs 1E12 vs PBMC comparison. C) & D) Scree plots of the first 18 principal components for PCA plot a and b, respectively.

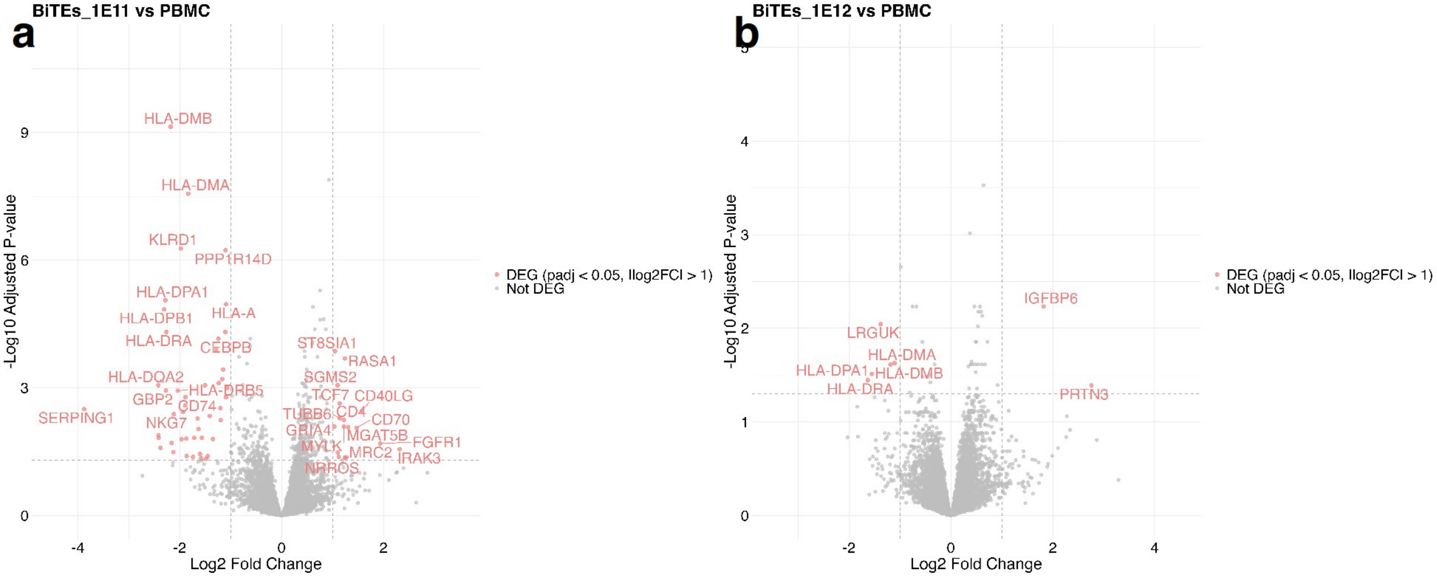


***Supplemental Figure 16:*** A) Volcano plot of BiTEs 1E11 and b) BiTEs 1E12 vs PBMC conditions. Differentially expressed genes (padj > 0.05 and |log2 fold change| > 1 are red with the top 15 DEGs (-log10(padj) *|log2FC|) labelled per side. Low count genes were filtered to keep counts greater or equal to 10 for at least six samples before processing with Deseq2.

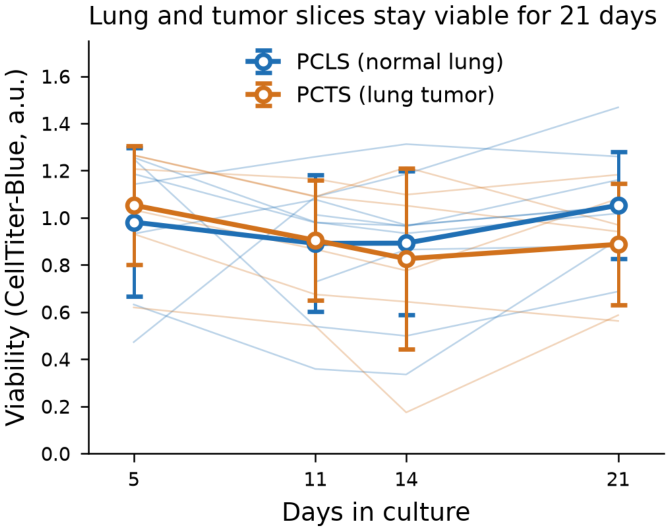


***Supplemental Figure 17**:* **Human normal lung and lung tumor precision-cut slices remain metabolically viable for 21 days in culture.** Normal lung slices (PCLS) and tumor slices (PCTS) were prepared from a single NSCLC adenocarcinoma resection (patient hLT03), inflated with 2.0% low melting point agarose, sectioned at 350 μm on a vibrating blade microtome and cultured in DMEM/F-12 supplemented with 10% FBS in 48-well plates, one slice per well. Metabolic activity was measured in the same wells by CellTiter-Blue at days 5, 11, 14 and 21 of culture. Points are the group mean of n=9 normal lung slices (n=7 at day 5) and n=6 tumor slices; thin lines behind the means show each individual slice followed across the time course. Values are blank-subtracted absorbance readings in arbitrary units. Data are mean (SD).

No AAV control tumor

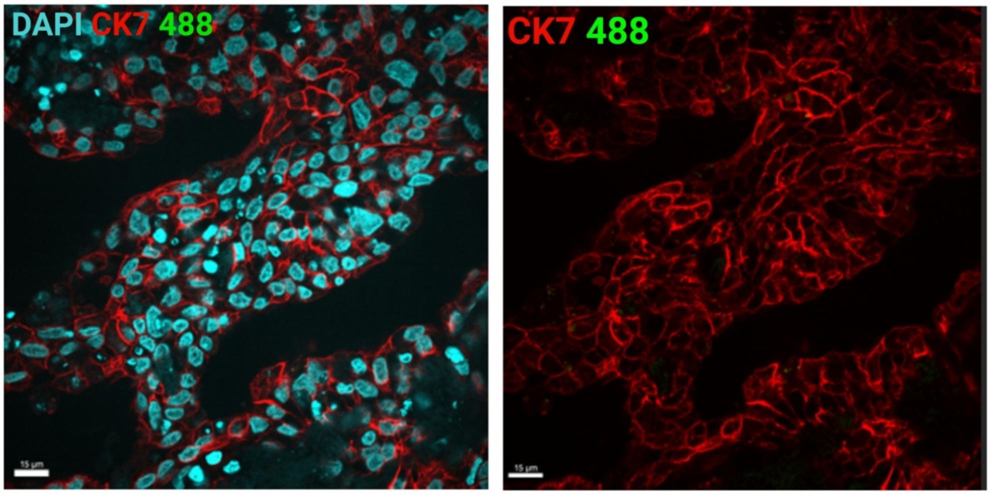


***Supplemental Figure 18.*** Precision-cut slices (350 µm) of human lung tumor cultured for 5 days and used as negative control for AAV-GreenLantern immunofluorescence shown in Figure 8. Untreated tumor slices were stained for DAPI (cyan), CK7 (red) and the 488 channel was also scanned.

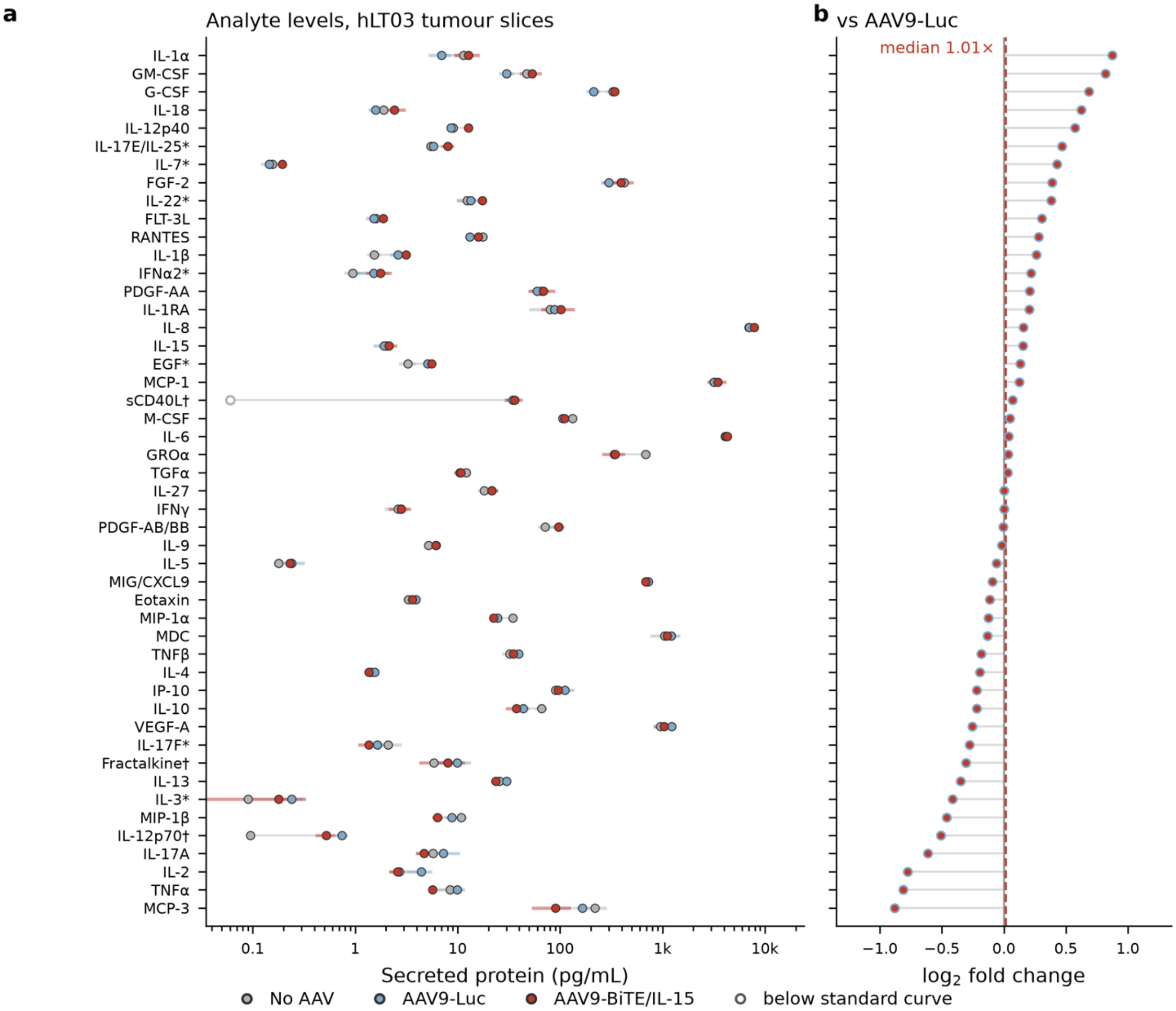


***Supplemental Figure 19.*** **Secreted cytokines and chemokines in human lung tumor slice supernatant.** (a) Concentration of all 48 analytes 5 days after no vector, AAV9-Luc or AAV9-2b2b-BiTE/IL-15 addition, ranked by fold change against the vector control; dots are the mean of n = 2 slices and the tint spans the two slices. (b) log2 fold change of the treated arm against the vector control; dashed line, panel median (1.01-fold). Asterisks mark analytes extrapolated below the lowest standard and daggers analytes below the standard curve in at least one slice. No statistical test was applied.
